# Construction of dual-modified oligonucleotide libraries for selecting aptamers with enhanced robustness and target recognition properties

**DOI:** 10.64898/2026.12.23.776558

**Authors:** Kaito Nitatouge, Kenta Ishida, Hidekazu Hoshino, Yoko Senga, Masahiro Oka, Nobumichi Ohoka, Yosuke Demizu, Takao Inoue, Satoshi Obika, Yuuya Kasahara

**Author notes:** Corresponding author: Correspondence should be addressed to Y.K.

## Abstract

Aptamers are nucleic acid-based molecules with diverse therapeutic and drug delivery applications. Their practical use requires high biological stability and strong target affinity. To achieve this, we synthesized a novel nucleoside triphosphate, 2′-OMe-U^trp^TP, which carries a 2′-*O*-methyl (2′-OMe) modification on the ribose moiety and an indole modification on the nucleobase. This facilitated the construction of a library that was fully modified with 2′-OMe for enhanced stability and partially modified with indole groups to expand binding targets. The enzymatic synthesis of this dual-modified oligonucleotide library containing 2′-OMe-U^trp^ was systematically optimized evaluating the effects of reaction temperature and Mn^2+^ concentration, thus ensuring efficient and high-fidelity extension. Using Systematic Evolution of Ligands by EXponential Enrichment, we compared the performance of a dual-modified oligonucleotide library with that of a conventional 2′-OMe-modified oligonucleotide library. The dual-modified oligonucleotide library yielded several aptamers with superior binding activities, demonstrating its potential for generating highly functional molecules. These results underscore the advantages of dual-modified oligonucleotide libraries in overcoming the limitations of traditional aptamers and highlight their value in the development of advanced therapeutics.

## Introduction

Aptamers are target-specific oligonucleotides with potential applications in molecular-targeted drugs and delivery tools.^1^ Typically, aptamers are selected from a random sequence oligonucleotide library using a method termed Systematic Evolution of Ligands by EXponential Enrichment (SELEX),^2,3^ which entails iterative cycles of selection and amplification. SELEX relies on polymerase-mediated amplification of selected sequences. Moreover, the selection of RNA or xeno-nucleic acid (XNA) aptamers requires additional processes, including reverse transcription and transcription. XNAs, which possess bulky sugar substituents that prevent nuclease recognition, are not readily incorporated by wild-type polymerases, rendering the selection of XNA aptamers particularly challenging. To address this limitation, post-modifications that partially introduce modifications to the DNA or RNA aptamers have been used to generate XNA aptamers. For example, the approved drugs Macugen and Izervay were chemically modified with 2′-*O*-methyl-RNA (2′-OMe) and 2′-fluoro-RNA (2′-F) groups to enhance their biological stability.^4,5,6^ However, full substitution of aptamer sequences with XNAs is impractical because such modifications can change the structure of the aptamer and significantly impair its binding activity. This limitation has been addressed by developing X-SELEX, which performs SELEX using an XNA library.^7^

Recent advances in polymerase engineering have facilitated the enzymatic synthesis of sugar-modified oligonucleotides.^8,9,10^ We previously developed KOD DNA polymerase mutants, including KOD DGLNK, which facilitates the enzymatic synthesis of oligonucleotides fully modified with 2′,4′-bridged nucleic acid (2′,4′-BNA)/locked nucleic acid (LNA) or 2′-OMe.^11^ These innovations enabled the use of SELEX to generate aptamers with improved biological stability. Nevertheless, further development of aptamers as practical therapeutic and delivery platforms requires greater biostability and diversification of their interaction modalities. It is well-established that the introduction of lipophilic substituents can enhance the target-binding capabilities of aptamers.^12^ Chaput et al. demonstrated that SELEX on TNA libraries with partial base modifications enhanced the aptamer binding affinity.^13,14^ Previously, we successfully improved the functionality of selected aptamers by introducing 5-(3-(3-(1*H*-indol-3-yl) propanamido)prop-1-en-1-yl) uridine (5-((3-indolyl)propionamide-*N*-allyl)-2′-deoxyuridine: U^trp^) into a library.^15,16,17^

In the present study, we developed a dual-modified oligonucleotide library. This library was fully modified with 2′-OMe to enhance biological stability and partially modified with indole groups to diversify interaction modalities. To facilitate enzymatic synthesis of this library, we synthesized a dual-modified nucleoside triphosphate, 2′-OMe-U^trp^TP, and utilized KOD DGLNK for its incorporation. We investigated the effects of reaction temperature and divalent metal ions on the synthesis efficiency and fidelity. Finally, we demonstrated the utility of this dual-modified oligonucleotide library by comparing the aptamers selected from both the 2′-OMe-modified and dual-modified oligonucleotide libraries.

## Results

### Synthesis of 2′-OMe-U^trp^TP

Starting from commercially available compound **1**, compound **2** was synthesized via a previously reported Pd-catalyzed cross-coupling reaction.^18^ The 5′-hydroxy group of compound **2** was selectively protected with a 4,4′-dimethoxytrityl (DMTr) group, whereas the 3′-hydroxy group was protected with an acetyl group, yielding compound **3**. Subsequent deprotection of the 5′-DMTr group using trifluoroacetic acid afforded compound **4**. Using the method described by Ludwig et al.,^19^ triphosphorylation and subsequent deprotection of the 3′-acetyl group were performed to produce compound **5**. 3-(1*H*-indol-3-yl) propanoic acid was converted to its *N*-hydroxysuccinimide (NHS) ester, which underwent an amide coupling reaction with compound **5** to yield the target compound, 2′-*O*-methyl-5-(3-(3-(1*H*-indol-3-yl)propanamido)prop-1-en-1-yl) uridine-5′-triphosphate (2′-OMe-U^trp^TP). The synthesized triphosphate derivative **6** was purified using reverse-phase ion-pair high-performance liquid chromatography (Figure S1).

### Synthesis of a dual-modified oligonucleotide library

To synthesize a dual-modified oligonucleotide library, 2′-OMe-A, G, CTP, and 2′-OMe-U^trp^TP were used as substrates, with KOD DGLNK as the polymerase (Figure 1). For substrates with bulky sugar modifications such as 2′-OMe, Mn^2+^ is commonly used to enhance extension efficiency.^20^ According to conditions under which KOD DGLNK successfully extended 2′-OMe chains, the Mn^2+^concentration was set to 1.0 mM. The reaction temperature was initially set to 37, 45, 50, 55, 60, or 65°C and then gradually increased to 74°C, the optimal polymerization temperature for KOD DNA polymerase, allowing stable primer-template hybridization during the early stage of the reaction.^21,22^ Complete extension products were synthesized under all tested conditions, and the highest extension efficiency was observed when the reaction temperature was gradually increased from 60 to 74°C (Figure S2).

**Figure 1.**
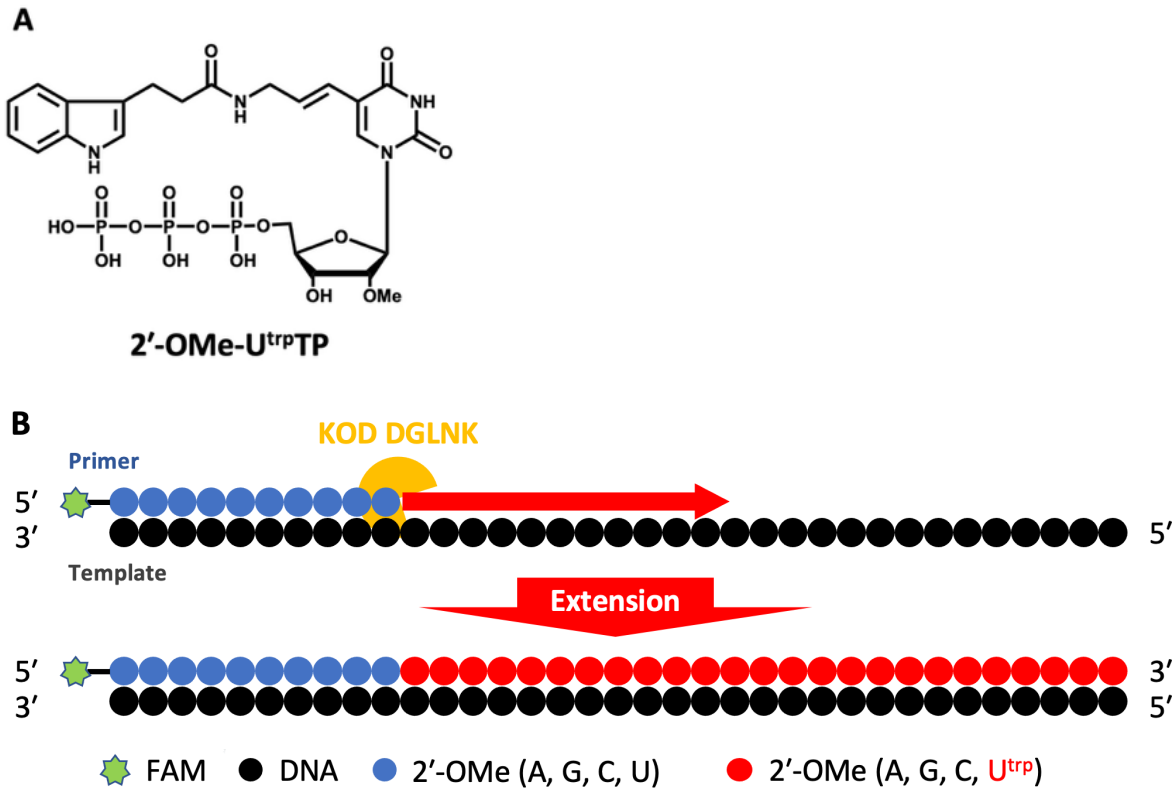
Primer extension of a dual-modified oligonucleotide library. (A) Chemical structure of 2′-OMe-U^trp^TP. (B) Schematic representation of primer extension.

### Primer extension of a dual-modified oligonucleotide library with the extended random region

Oligonucleotides exhibit increased structural diversity as their chains are extended. Consequently, expanding the random region of a library is expected to increase its structural diversity, potentially providing a greater range of conformations particularly in the presence of base modifications. As noted in the previous section, enzymatic synthesis of a dual-modified oligonucleotide library with a 30 nt random region was successfully achieved. To establish an efficient method for synthesizing a dual-modified oligonucleotide library with an extended random region, we examined the effect of doubling the random region from 30 to 60 nt on extension efficiency (Figure S3). Formation of fully extended products was reduced with the 60 nt random region. Based on these results, we attempted to enhance reaction efficiency by optimizing the reaction conditions. Because the extension reaction ceases when the primer and template dissociate, an initial reaction temperature of 60°C was chosen to minimize the dissociation of the 2′-OMe primer from the DNA template. Subsequently, the effects of reaction temperature and polymerase concentration were systematically evaluated. The results demonstrated that increasing the polymerase concentration and prolonging the reaction time significantly increased the proportion of fully extended products. The optimal conditions were determined to be a reaction time of 4 h and a polymerase concentration of 600 ng/µL, as further increases in either parameter resulted in little or no improvement in the proportion of fully extended products (Figure 2).

**Figure 2.**
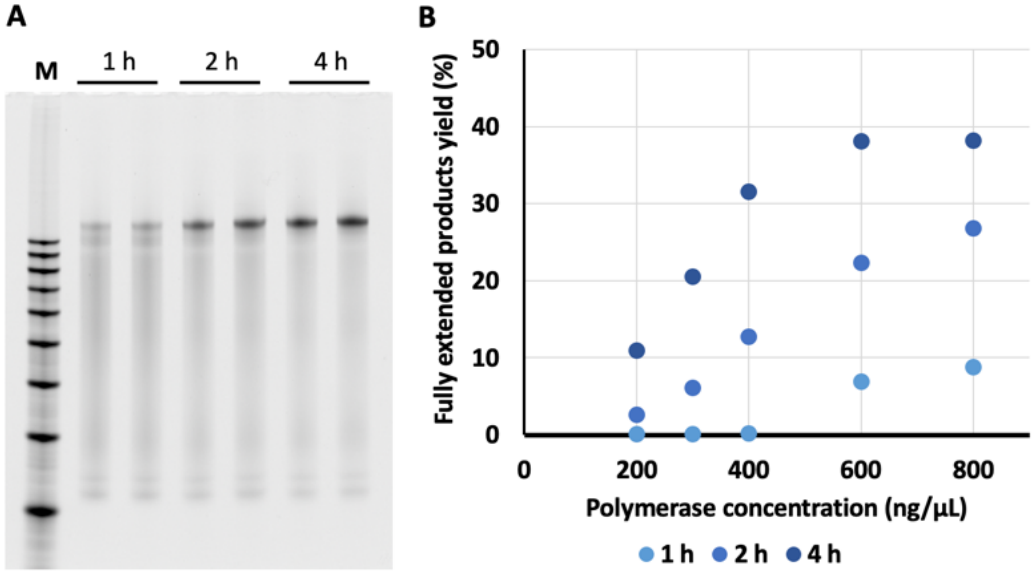
Evaluation of the effect of reaction time and polymerase concentration on the yield of fully extended products. (A) A gel image of primer extension. “M” indicates 5′-FAM-labeled DNA 10 base ladder marker (20, 30, 40, 50, 60, 70, 80, 90, and 100 nt). Left and right lanes of each incubation time were 600 and 800 ng/µL KOD DGLNK, respectively. (B) Quantification of fully extended products yield of each reaction conditions.

Next, the reaction temperature was adjusted around 60°C, and the products were classified into regions with shorter, incomplete, full, and excessive extensions. The proportions of each region were determined (Figure S4). The results showed that, as the temperature increased, the proportion of region with shorter extensions increased. In addition, as the temperature increased, the proportion of partially extended region decreased. Based on these results, the optimal reaction temperature was determined to be 62°C. Subsequently, the effects of template and substrate concentrations on the full-length extension were examined, and the initial conditions were considered optimal (Figure S5). The template concentration results were reasonable given that the primer concentration was set at 0.4 µM. In addition, the total substrate concentration of 0.8 mM for the four components was aligned with the optimal substrate concentration for PCR.^23^ Furthermore, when comparing Mn^2+^ concentrations in the range of 0.25–2.5 mM, the proportion of fully extended products plateaued at 1.0 mM, which was the concentration used in the initial conditions (Figure S5). As the Mn^2+^ concentration increased, the proportion of bands corresponding to excessive extension also increased linearly. Based on the amounts of fully and excessively extended products, the initial Mn^2+^ concentration of 1.0 mM was considered optimal. Finally, the initial and optimized conditions for the dual-modified oligonucleotide extension were compared with those for typical DNA extension. This comparison showed that the yield of the fully extended 100 nt products increased more than two-fold (Figure 3). These findings demonstrated that the optimization of reaction conditions, such as reaction temperature and polymerase concentration, significantly improved the enzymatic synthesis of a dual-modified oligonucleotide library with an extended random region.

**Figure 3.**
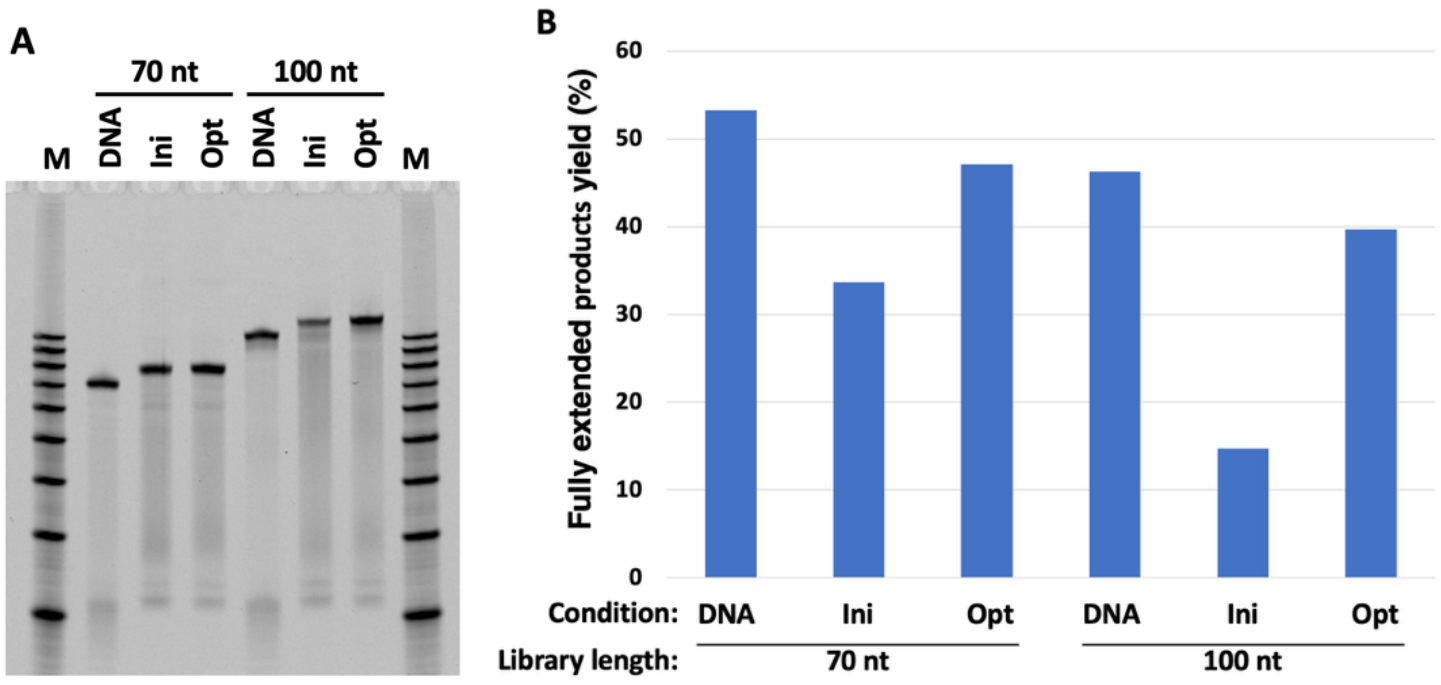
Comparison of fully extended products yield between dual-modified oligonucleotide libraries under initial and optimized conditions. (A) A gel image of primer extension. “M” indicates 5′-FAM-labeled DNA 10 base ladder marker. “DNA” indicates DNA extension [1× KOD Dash^®^ buffer, 0.4 µM 5′-FAM-labeled DNA forward primer, 0.5 µM DNA template (70 nt library template 1 or 100 nt library template), 0.2 mM dNTPs, 0.005 U/µL KOD Dash, reaction temperature was set at 74°C for 5 min]. “Ini” indicates initial condition [1× KOD Dash^®^ buffer, 0.4 µM 5′-FAM-labeled 2′-OMe forward primer, 0.5 µM DNA template (70 nt library template 1 or 100 nt library template), 0.2 mM 2′-OMe-ATP, 2′-OMe-CTP, 2′-OMe-GTP, 2′-OMe-U^trp^TP, 1.0 mM MnSO_4_, 300 ng/µL KOD DGLNK, and the reaction temperature was initially set at 60°C for 5 min, and then increased to 74°C over 50 min and maintained at 74°C for an additional 5 min]. “Opt” indicates optimal condition [600 ng/µL KOD DGLNK, reaction temperature was set at 62°C for 4 h, and the other condition is the same as “Ini”]. (B) Quantification of the yield of fully extended products under each reaction condition.

### Effect of divalent metal ion on fidelity

As described in the previous section, we successfully increased the proportion of fully extended products in the dual-modified oligonucleotide libraries. In addition, ensuring accurate transfer of sequence information during the transcription and reverse transcription steps in SELEX is essential. Excessive accumulation of errors in these processes can ultimately result in screening failure; thus, it is crucial to optimize the transcription and reverse transcription conditions to achieve not only a high yield of fully extended products but also high fidelity. We evaluated the effects of reaction conditions, including reaction temperature and divalent metal ion concentrations, on the fidelity of dual-modified oligonucleotide library synthesis. Initially, transcription was performed using a single-stranded DNA template, 2′-OMe-U^trp^TP, and KOD DGLNK under specific conditions to synthesize the XNA strands. Following transcription, the DNA template was removed, and reverse transcription was conducted to convert the XNA strands back into DNA. The resulting DNA strands were sequenced using next-generation sequencing, and fidelity was assessed by comparing the sequences to the original parent sequence. Reverse transcription conditions were adapted from previously established protocols for 2′-OMe-modified oligonucleotides. A comparison of the transcription results under different conditions revealed that increasing Mn^2+^ concentrations led to greater excessive extension. Furthermore, substituting Mg^2+^ with Mn^2+^ inhibited this extension (Figure S6).

Next, the transcription products were reverse transcribed, and the per-base error rate was determined by sequencing (Figure 4A). The results indicated that as the Mn^2+^ concentration increased, the error rate significantly increased. In contrast, when Mg^2+^ was omitted and the concentration of Mn^2+^ was reduced, the error rate decreased. These findings suggest that the type of divalent metal ion and its concentration jointly influence the error rate. The error rate at 1.0 mM Mn^2+^ was comparable to that observed when extending fully 2′-OMe-modified oligonucleotides with 1.0 mM Mn^2+^,^11^ suggesting that the base modification in the dual-modified nucleotide has minimal impact on fidelity. Mutation trend analysis showed that misincorporation of 2′-OMe-U^trp^ or 2′-OMe-G in place of 2′-OMe-C increased with increasing Mn^2+^ concentration. (Figure 4B and S7). To assess the sequence dependence of these mutations, we compared the frequencies of 2′-OMe-G and 2′-OMe-U^trp^ misincorporation in place of 2′-OMe-C at positions 13 and 28 respectively with those at other positions where 2′-OMe-C was expected to be incorporated (Figure 4C and S8). The results indicated that both types of misincorporation were sequence-dependent, with mutation of 2′-OMe-U^trp^ at position 28 being sensitive to Mn^2+^ concentration. Based on these results, we hypothesized that the incomplete extension bands observed during transcription were caused by the mutation at position 28, leading to the termination of extension. To test this hypothesis, we analyzed incomplete extension bands using liquid chromatography-mass spectrometry (LC-MS). The LC-MS results were consistent with this hypothesis (Figure S9).

**Figure 4.**
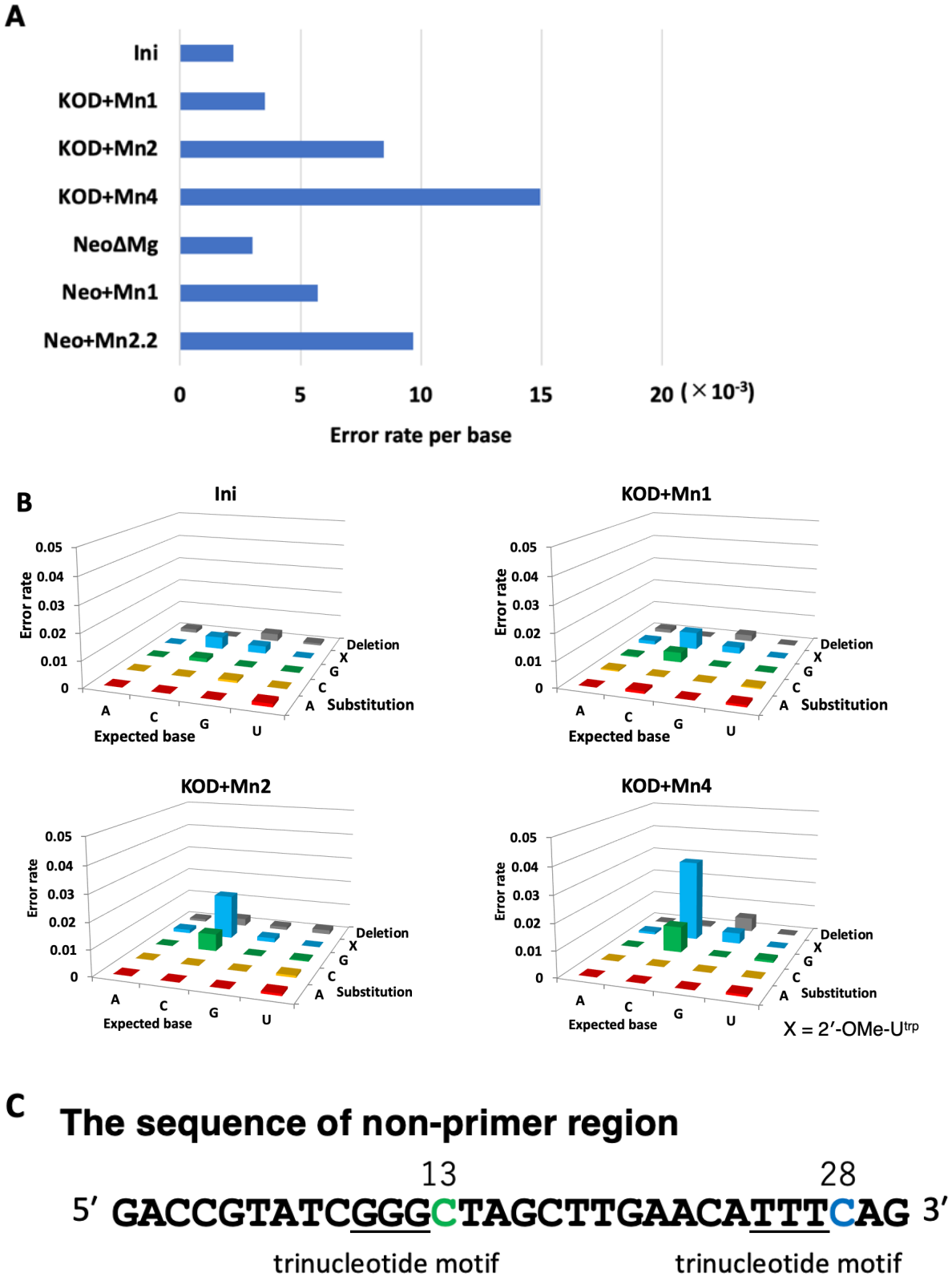
Error profile of synthesis of a dual-modified oligonucleotide and reverse transcription. “Ini” designates the initial condition. Conditions using 1× KOD Dash^®^ buffer (containing 1.2 mM Mg^2+^) with the addition of 1.0, 2.0, and 4.0 mM Mn^2+^ are labeled “KOD+Mn1,” “KOD+Mn2,” and “KOD+Mn4,” respectively. Corresponding variants prepared with 1× PCR Buffer for KOD-Plus-Neo (containing no Mg^2+^) are designated as follows: “Neo+Mn1” (1.2 mM Mg^2+^, 1.0 mM Mn^2+^), “NeoΔMg” (0 mM Mg^2+^, 1.0 mM Mn^2+^), and “Neo+Mn2.2” (0 mM Mg^2+^, 2.2 mM Mn^2+^). (A) Error rates were calculated from 9000 bases for each condition. (B) Details of the mutations in each condition. (C) Sequence of the dual-modified oligonucleotide used in the fidelity assay, excluding the primer-binding regions. Numbers indicate nucleotide positions from the 5′ end of the non-primer region.

### Selection of XNA aptamers

To evaluate the effect of base modifications, in addition to sugar modification, on aptamer generation, we sought to develop aptamers targeting STIP1 homology and U-box-containing protein 1 (STUB1),^24^ an intracellular protein, using both a 2′-OMe-modified library and a dual-modified oligonucleotide library. For this SELEX, both fidelity and short reaction times were prioritized. Accordingly, a dual-modified oligonucleotide library was synthesized under the initial conditions. SELEX was performed for six rounds with each library, and based on enrichment profiles, the top five sequences from the 2′-OMe library (Apt-1–5U) and the top seven sequences (Apt-1–7U^trp^) from the dual-modified oligonucleotide library, along with an aptamer containing four consecutive U^trp^ residues (Apt-10U^trp^), were selected for binding evaluation. Electrophoretic mobility shift assay results indicated that none of the aptamer candidates from the 2′-OMe library formed detectable complexes with STUB1 (Figure S10). In contrast, most of the aptamer candidates from the dual-modified oligonucleotide library successfully formed complexes with STUB1 (Figure S10). Among these, Apt-10U^trp^ exhibited the highest binding affinity, with a dissociation constant (*K*_D_) of 88 ± 8 nM, representing an approximately 9-fold improvement in binding affinity compared to that of the initial library (Figure 5). These findings underscore that base modifications that expand interaction modalities enhance the development of highly functional aptamers. Furthermore, they demonstrate that base modifications are effective not only for DNA and TNA but also for 2′-OMe RNA.

**Figure 5.**
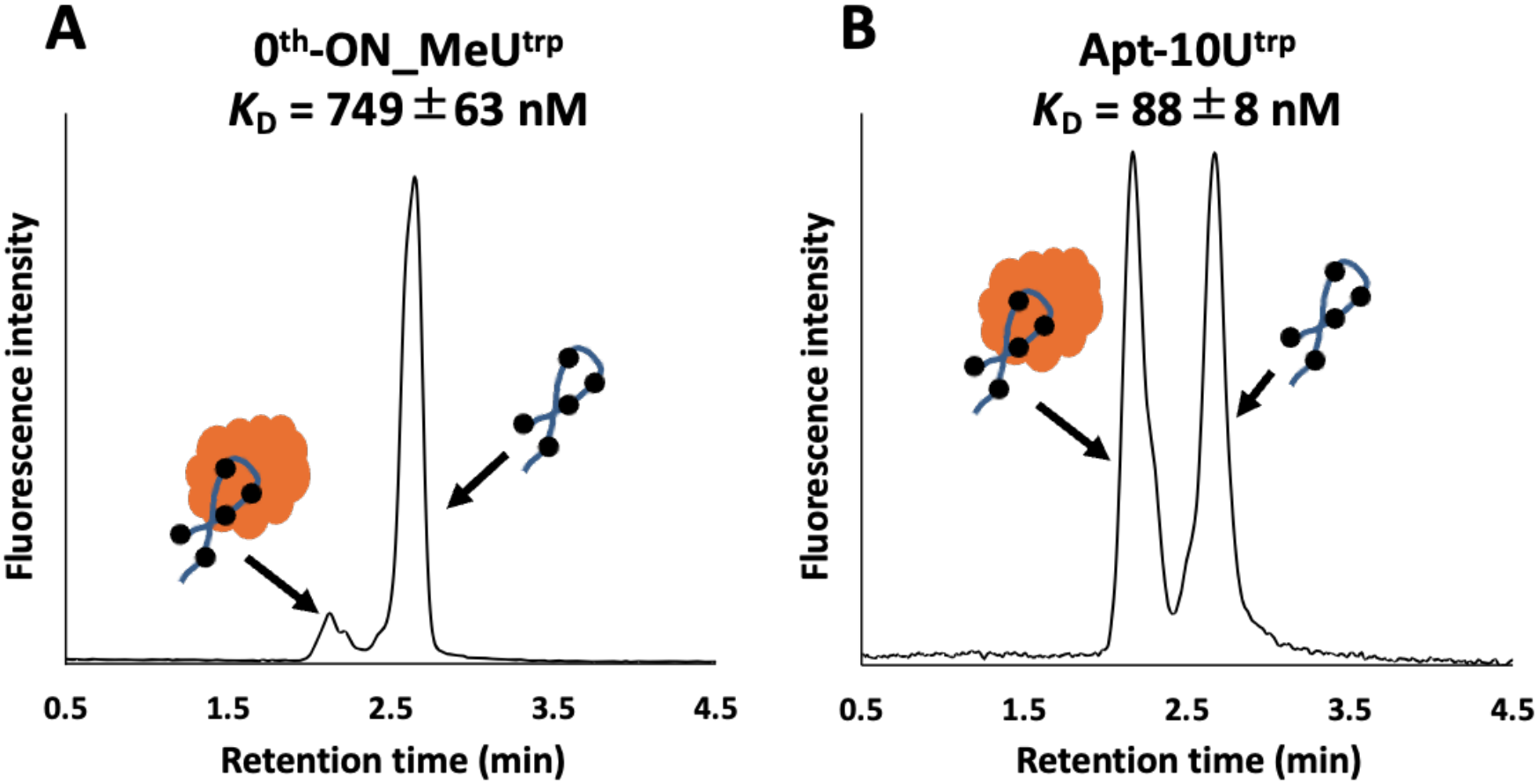
Evaluation of binding affinity to STUB1 using capillary electrophoresis. (A) *K*_D_ value of 0^th^-ON_MeU^trp^ that is initial dual-modified oligonucleotide library. The earlier eluting peaks include aptamer-protein complex. The later eluting peaks include unbound aptamer. (B) *K*_D_ value of Apt-10U^trp^.

## Discussion

This study demonstrated the construction of a dual-modified oligonucleotide library with potentially improved biological stability and enhanced chemical diversity. The library was synthesized enzymatically using a newly developed dual-modified nucleoside triphosphate, 2′-OMe-U^trp^TP, and KOD DGLNK with optimized reaction conditions enabling efficient and high-fidelity extension. Using this library, we obtained aptamers that bound to the intracellular target STUB1 with an affinity of 88 ± 8 nM, whereas the same selection process failed without base modification.

In primer extension experiments, the optimal reaction temperature was 62°C, although the optimal temperature for extension of natural DNA substrates by KOD DNA polymerase is approximately 74°C (Figure S4).^21,22^ This discrepancy likely reflects the opposing effects of elevated temperatures on primer–template stability and polymerization efficiency. Although higher temperatures may promote the dissociation of the primer–template duplex, thereby reducing full-length extension, particularly for templates containing a randomized region, they may also reduce the accumulation of partially extended products by helping to overcome the activation energy barrier during polymerization. These findings were consistent with a *T*_onset_ of 64°C determined by differential scanning calorimetry (Figure S11). The slightly lower optimal temperature relative to *T*_onset_ can reflect the duplex destabilization caused by bulky modifications at the 5-position of uracil.^25,26^ Taken together, these results indicate that the reaction temperature must balance both duplex stability and extension efficiency.

In fidelity analysis, we found that the incomplete extension bands observed during transcription could be attributed to mutation of 2′-OMe-U^trp^ in place of 2′-OMe-C at position 28, which caused premature termination (Figure S9). Moreover, the frequency of these mutations increased in a Mn^2+^ concentration-dependent manner (Figure 4B), highlighting that excessive Mn^2+^ promotes misincorporation and facilitates extension from mismatched termini. Notably, the two mutation sites were located immediately downstream of the trinucleotide motifs, suggesting the possible involvement of polymerase slippage (Figure 4C). Consequently, improving transcription fidelity may not only enhance sequence accuracy but also increase the proportion of fully extended products.

The present fidelity analysis demonstrates that sequence information encoded in dual-modified oligonucleotides can be recovered by reverse transcription. An additional advantage of this reverse transcription compatibility is that sequence information can be recovered directly from selected oligonucleotides without the need for genotype barcodes. In many display-based screening platforms, including nucleic acid and peptide display systems, functional molecules are linked to genotype tags to enable sequence identification following selection.^27^ Although such approaches have been successfully applied to the discovery of functional binders, the requirement for genotype barcodes increases molecular complexity and may limit their applicability in cellular environments, where barcode molecules composed of natural nucleic acids can be susceptible to degradation. Taken together, the dual-modified oligonucleotide library, which enables barcode-free sequence recovery, may be useful for future intracellular selection and target discovery.

In summary, we successfully selected aptamers with a high affinity for their target using a dual-modified oligonucleotide library, a process that failed in the absence of base modification. This outcome highlighted the potential of combining 2′-OMe-modification and hydrophobic indole modification to enhance aptamer functionality. The development of highly functional aptamers will accelerate their use as molecular glues, targeted therapeutics, and delivery vehicles.

## Materials and methods

### Synthesis of 2′-OMe-U^trp^TP

All reagents and solvents were purchased from commercial suppliers and used without purification unless otherwise specified. All reactions were carried out under Ar atmosphere. Nucleoside triphosphates were purified by ion pair RP-HPLC Purification using HPLC (Shimadzu, Kyoto, Japan). The column temperature was 40°C, with a flow rate of 1.0 mL/min, and detection at 260 nm. Mobile phase A consisted of 100 mM triethylamine acetic acid solution (pH 6.9), and mobile phase B was methanol. After purification, the product was lyophilized and subsequently quantified by UV absorbance. The concentration of 2′-OMe-U^trp^TP was determined using the molar extinction coefficient reported for TriLink’s 5-[(3-Indolyl)propionamide-*N*-allyl]-2′-deoxyuridine-5′-triphosphate (N-2065) as a reference.

### Primer extension

The DNA templates were purified with denaturing polyacrylamide gels and desalted using a Vivaspin instrument (Sartorius, Goettingen, Germany). The reaction mixture [1× KOD Dash^®^ buffer or 1× PCR buffer for KOD-Plus-Neo (TOYOBO, Osaka, Japan), 5′-FAM-labeled 2′-OMe forward primer (Nihon Bioservice, Saitama, Japan), DNA templates (Invitrogen, Thermo Fisher Scientific, Tokyo, Japan), 2′-OMe-ATP, 2′-OMe-CTP, 2′-OMe-GTP (TriLink BioTechnologies, San Diego, CA, USA), and 2′-OMe-U^trp^TP (0.2 mM), and MnSO_4_ or MgSO_4_] was prepared. Then, annealing was performed by incubating at 94°C for 1 min followed by gradual cooling to 25°C over 30 min (2.4°C/min). Subsequently, KOD DGLNK was added and incubated. KOD DGLNK was expressed and purified according to a previous report.^11^ The reaction was stopped by stop buffer 1 (aqueous 3 mM EDTA containing 0.1% bromophenol blue and aqueous 7 M urea) and heated for 5 min at 95°C. The reaction was analyzed by 10% denaturing urea-PAGE (200 V, 32 min, 55°C). PAGE images were recorded on Chemi-Doc (Bio-Rad Laboratories, Hercules, CA, USA) and analyzed by Image LabTM (Bio-Rad Laboratories).

### Fidelity Assay

The excess divalent metal ions in the solution of transcripts were removed by gel filtration using Econo Spin^TM^ EP-31401 (GeneDesign, Osaka, Japan). The mixture containing transcripts, 1× DNase I Reaction Buffer, and DNase I (200 U/mL) (New England Biolabs, Ipswich, MA, USA) was prepared and incubated at 37°C for 1 h. Then, Proteinase K (72 U/mL) (New England Biolabs) was added, and the mixture was incubated at 37°C for 30 min. The reaction was stopped by stop buffer 2 (0.1% bromophenol blue and aqueous 7 M urea) and heated for 5 min at 95°C. The transcripts were purified with denaturing polyacrylamide gels and desalted using a Vivaspin instrument.

To produce cDNA of transcripts, the reaction mixture for reverse transcription was prepared. The reaction mixture containing transcripts, dNTPs (0.2 mM) (TOYOBO), 1× KOD buffer 2 (TOYOBO), and MnSO_4_ (1 mM) was incubated to anneal with reverse primer_Cy5 (0.1 µM) (Hokkaido System Science, Hokkaido, Japan) at 37°C for 30 min. KOD DLK (10 ng/μL) was then added and incubated at 37°C for 1 h. KOD DLK was also expressed and purified according to a previous report.^11^ Subsequently, PN1 buffer (500 µL) (QIAGEN, Hilden, Germany) and sodium acetate (3 µL, 3 M) were added to the mixture containing cDNA. The mixture was applied to a NucleoSpin Gel and PCR Clean-up Column (Takara Bio, Shiga, Japan) and centrifuged at 3,800 × g for 1 min at 25°C. The filtrate was discarded, and 500 µL PB buffer (QIAGEN) was added to the column, followed by centrifugation at 3,800 × g for 1 min at 25°C. The filtrate was also discarded, and 500 µL PE buffer (QIAGEN) was added to the column and centrifuged under the same conditions. After discarding the flow-through, the column was centrifuged again at 3,800 × g for 1 min at 25°C to remove residual buffer. Diminished water was added to the column, followed by centrifugation at 3,800 × g for 1 min at 25°C, and the eluate was collected.

The eluted cDNA was subjected to PCR in the presence of 1× KOD Dash^®^ buffer, forward primer_PHO (0.3 µM), reverse primer_Cy5 (0.4 µM), KOD Dash polymerase (0.005 U/µL) (TOYOBO), and dNTPs (0.2 mM). The PCR protocol was as follows: 94°C for 1 min, 24 cycles of 94°C for 30 s, 54°C for 30 s, and 74°C for 1 min, followed by final extension 74°C for 5 min. Moreover, the products were modified by adaptor sequences and analyzed by next-generation sequencing using the MiSeq system (Illumina, San Diego, CA, USA) with the MiSeq Reagent Kit Nano v2 (Illumina) according to the supplied manual, and the obtained results were analyzed using AptaSUITE.^28^ The raw error rate was determined by counting the number of misincorporations, insertions, and deletions in 9,000 bases. Corrected error rates were estimated from the control error rate derived from DNA template. The corrected error rates equaled the raw error rate minus the control error rate.

### **X-**SELEX

2′-OMe-modified library and dual-modified oligonucleotide library were synthesized in the same way as above using 70-mer library template 2 as a DNA template, and 2′-OMe-UTP or 2′-OMe-U^trp^TP. The reaction temperature was initially set at 60°C for 5 min, and then increased to 74°C over 50 min and maintained at 74°C for an additional 5 min. After extension, DNase I (95 U/mL) was added, and the mixture was incubated at 37°C for 1 h. Proteinase K (36 U/mL) was then added, followed by incubation at 37°C for 30 min. The reaction was terminated by the addition of stop buffer2. Finally, 2′-OMe-modified library and dual-modified oligonucleotide library were purified by 10% denaturing urea-PAGE.

For selection of aptamers, magnetic beads (Dynabeads M-270 Streptavidin; 10 mg/mL, 100 µL) (Thermo Fisher Scientific, Waltham, MA, USA) were placed on a DynaMag magnet and washed three times with 1× PBS. After washing, the beads were resuspended in 1× PBS and divided into two aliquots of 50 µL each (designated as Beads A and Beads B), followed by removal of the supernatant. Beads A were incubated with the library [(0.2 µM in 1× PBS_AMT (8 mM Na_2_HPO_4_, 1.46 mM KH_2_PO_4_, 136 mM NaOAc, 2.68 mM KOAc, 0.5 mM Mg(OAc)_2_, 0.05% Tween20), 50 µL)] at 37°C and 1500 rpm for 15 min. Separately, Beads B were incubated with biotinylated STUB1 (12 µg/mL in 1× PBS, 300 µL) under the same conditions, followed by removal of the supernatant. The supernatant from Beads A was then collected and added to Beads B, and the mixture was incubated again at 37°C and 1,500 rpm for 15 min. Beads B were subsequently washed three times with 1× PBS_AMT to remove aptamers with low affinity to STUB1, and the supernatant was discarded.

For reverse transcription, a reaction mixture containing DNA primer (reverse primer 2; 0.1 µM), dNTPs (0.2 mM), 1× KOD Dash buffer, and MnSO_4_ (1.0 mM) was added to Beads B and incubated at 37°C for 10 min. KOD DLK (10 ng/µL) was then added, followed by incubation at 60°C for 20 min. The cDNA was purified and amplified in the same way as above using 5′-Cy5-labeled reverse primer 2 as reverse primer. The PCR products were 100-fold diluted and amplified again. To the reaction mixture, 1× Lambda Exonuclease Reaction Buffer and 0.5 U/µL Lambda Exonuclease (New England Biolabs) were added, and the solution was incubated at 37°C for 1 h. Subsequently, sodium acetate (3 M, 40 µL) and ethanol (1,000 µL) were added, and the mixture was incubated at −20°C for 30 min to precipitate DNA. After centrifugation at 16,000 × g for 15 min at 4°C, the supernatant was removed, and the pellet was dried. The residue was resuspended and desalted using a Vivaspin. After desalting, the sample was dried under reduced pressure and resuspended in water to a final concentration of 5 µM. In the next round, each library was synthesized using this DNA template. This process was repeated six times before sequence analysis. Sequence analysis was conducted in the same way using MiSeq system and AptaSUITE.

### Capillary electrophoresis

Aptamer solution [aptamer (20 nM) in 1× TMT_10Na (20 mM Tris-HCl (pH 7.4), 1 mM MgCl_2_, 10 mM NaCl, 0.05% Tween 20)] was annealed by heating at 94°C for 1 min followed by gradual cooling to 25°C over 1 h. The annealed aptamer was then mixed with STUB1 solution [STUB1 (80 nM) in 1× TMT_10Na with salmon DNA (0.4 mg/mL)] and incubated at 37°C for 30 min. Capillary electrophoresis was subsequently performed under the following conditions: capillary length 30 cm; cartridge temperature 25°C; applied voltage +18 kV, running buffer 100 mM sodium borate (pH 8.35), excitation wavelength 488 nm, emission wavelength 520 nm. Capillary electrophoresis was performed using a PA 800 plus system (SCIEX, Framingham, MA, USA). An eCAP™ Capillary Tubing (30.2 cm (20 cm effective length) × 75 µm internal diameter × 375 µm outside diameter) (Beckman Coulter, Brea, CA, USA) was used as the capillary. The dissociation constant (*K*_D_) was calculated using the previously reported by Drabovich et al.^29^

## Data availability statement

The data that support the findings of this study are available from the corresponding author upon reasonable request.

## Acknowledgments

We would also like to thank Editage (www.editage.jp) for English language editing. This work was supported by the Japan Society for the Promotion of Science (JSPS) KAKENHI (grant number: 24H00840 [to Y.K.], 25K02395 [to Y.K.], 25K15323 [to Y.K.], 25K08833 [to H.H.], and 25K18603 [to K.I.]), the Japan Science and Technology Agency (JST) Support for Pioneering Research Initiated by the Next Generation (SPRING) (grant number: JPMJSP2138 [to K.N.]), and the Japan Agency for Medical Research and Development (AMED) (grant numbers: JP18ak0101102 [to Y.K.], JP21fk0108564 [to Y.K., M.O., N.O.], JP22gm1610010 [to Y.K.], JP223fa727001 [to Y.K.], JP23ak0101207 [to H.H.], and JP26ak0101303 [to H.H.]).

## Author contributions

Conceptualization: T.I., S.O., and Y.K.; Methodology: K.N., K.I., H.H., and Y.K.; Formal analysis: K.N. and K.I.; Investigation: K.N., K.I., Y.S., N.O., and Y.D.; Resources: K.N., K.I., and H.H.; Writing - Original Draft: K.N.; Writing - Review & Editing: K.I., H.H., M.O., N.O., Y.D., T.I., S.O., and Y.K.; Visualization: K.N. and K.I.; Supervision: T.I., S.O., and Y.K.; Project administration: Y.K.; Funding acquisition: K.N., K.I., H.H., M.O. N.O., and Y.K.

## Declaration of interests

The authors declare no competing interests.

## Notes

### Competing Interest Statement

The authors have declared no competing interest.

