## Supplementary information for "Construction of dual-modified oligonucleotide libraries for selecting aptamers with enhanced robustness and target recognition properties"

Corresponding author:

Correspondence should be addressed to Y.K. (y-kasahara@nibn.go.jp)


**Short title: Dual-modified libraries for aptamer discovery**

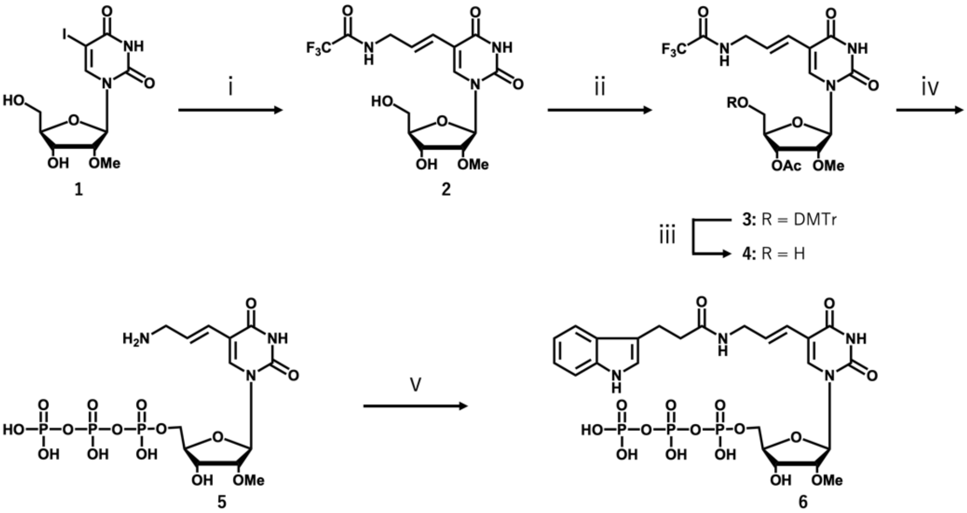


**Figure S1. Synthesis of 2′-OMe-$U^{trp}$TP**

(i) *N*-Allyl-2,2,2-trifluoroacetamide, $Na_2PdCl_4$, DMF, NaOAc buffer (pH = 5.2), 80°C, 1 h, 59%; (ii) DMTrCl, pyridine, rt, 5 h then DMAP, $Ac_2O$, rt, 12 h, 71%; (iii) TFA, $CH_2Cl_2$, rt, 30 min, 91%; (iv) 1) 2-chloro-4*H*-1,3,2-benzodioxaphosphorin-4-one, pyridine, dioxane, rt, 30 min; 2) $(nBu_3NH)_2H_2P_2O_7$, DMF, $Bu_3N$, rt, 1 h. 3) $I_2$, pyridine/$H_2O$, rt, 30 min. 4) aq. $NH_3$, rt, 2 h, 36% (4 step); (v) 2,5-dioxopyrrolidin-1-yl 3-(1*H*-indol-3-yl)propanoate, DIPEA, DMF/$H_2O$, 40°C, 1.5 h, 70%.

### Synthesis of 2′-*O*-methyl-5-(trifluoromethyl-3-acetyl-3-amino-1-propenyl)uridine (2)

Compound 1 (1.0 g, 2.6 mmol) was dissolved in DMF (18 mL) and NaOAc buffer (9.0 mL, pH = 5.2). *N*-Allyl-2,2,2-trifluoroacetamide (1.2 g, 7.8 mmol) and $Na_2PdCl_4$ (1.1 g, 3.9 mmol) were added, and the reaction mixture was stirred at 80°C for 1 h. After completion of the reaction, the mixture was filtered through Celite. The solvent was removed under reduced pressure, and the residue was purified by column chromatography ($CHCl_3$/MeOH = 85/15 to 80/20, amino silica), affording compound 2 (623 mg, 1.5 mmol, 59%).

$^1H$ NMR (400 MHz, DMSO-$d_6$): δ 11.51 (s, 1H), 9.69 (t, *J* = 5.3 Hz, 1H), 8.18 (s, 1H), 6.49–6.42 (m, 1H), 6.17 (d, *J* = 15.9 Hz, 1H), 5.85 (d, *J* = 4.4 Hz, 1H), 5.29 (t, *J* = 4.9 Hz, 1H), 5.17 (d, *J* = 6.2 Hz, 1H), 4.14 (dd, *J* = 5.3 Hz, 11.0 Hz, 1H), 3.89–3.81 (m, 4H), 3.73–3.68 (m, 1H), 3.61–3.57 (m, 1H), 3.37 (s, 3H). $^{13}C$ NMR (100 MHz, DMSO-$d_6$): δ 162.12, 156.26, 155.90, 149.57, 137.93, 124.38, 123.86, 117.43, 114.56, 109.94, 86.32, 84.98, 82.87, 68.00, 60.11, 57.59, 41.60. HRMS (MALDI): calcd for $C_{15}H_{18}N_3O_7F_3Na$ $(M+Na)^+$ 432.0989, found 432.0987.

**Synthesis of 3′-*O*-Acetyl-5′-*O*-dimethoxytrityl-2′-*O*-methyl-5-(trifluoromethyl-3-acetyl-3-amino-1-propenyl)uridine (3)**

Compound 2 (623 mg, 1.5 mmol) was dissolved in pyridine (15 mL). DMTrCl (559 mg, 1.65 mmol) was added, and the mixture was stirred at room temperature for 5 h. DMAP (18 mg, 0.15 mmol) and $Ac_2O$ (155 μL, 1.65 mmol) were then added, and the reaction was stirred for an additional 12 h at room temperature. Upon completion, the solvent was removed under reduced pressure, and the residue was diluted with ethyl acetate. The organic layer was washed with saturated sodium bicarbonate solution and brine, then dried over $Na_2SO_4$. After solvent removal, the residue was purified by column chromatography (hexane/ethyl acetate = 1/1), yielding compound 3 (803 mg, 1.06 mmol, 71%).

$^1H$ NMR (400 MHz, $CDCl_3$): δ 8.98 (s, 1H), 7.83 (s, 1H), 7.40–7.27 (m, 9H), 6.85 (dd, *J* = 1.7 Hz, 8.9 Hz, 4H), 6.41–6.31 (m, 2H), 6.09 (d, *J* = 4.5 Hz, 1H), 5.39 (t, *J* = 5.2 Hz, 1H), 5.23 (d, *J* = 15.7 Hz, 1H), 4.29–4.28 (m, 1H), 4.21 (t, *J* = 4.8 Hz, 1H), 3.80 (d, *J* = 1.8 Hz, 6H), 3.71–3.65 (m, 1H), 3.59 (dd, *J* = 2.1 Hz, 11.1 Hz, 1H), 3.52 (s, 3H), 3.45–3.36 (m, 2H), 2.13 (s, 3H).$^{13}C$ NMR (100 MHz, $CDCl_3$): δ 170.33, 161.71, 158.92, 158.87, 149.48, 143.65, 137.50, 135.51, 135.28, 130.26, 130.15, 128.44, 128.32, 127.53, 125.48, 125.22, 113.66, 111.50, 87.31, 87.23, 82.23, 81.58, 77.36, 70.39, 62.15, 59.34, 55.48, 42.71, 20.83. HRMS (MALDI): calcd for $C_{38}H_{38}N_3O_{10}F_3Na$ $(M+Na)^+$ 776.2402, found 776.2399.

**Synthesis of 3′-*O*-Acetyl-2′-*O*-methyl-5-(trifluoromethyl-3-acetyl-3-amino-1-propenyl)uridine (4)**

Compound 3 (92 mg, 0.12 mmol) was dissolved in $CH_2Cl_2$ (1.2 mL). trifluoroacetic acid (63 μL) was added, and the reaction mixture was stirred at room temperature for 30 min. After completion of the reaction, 1,2,4-triazole (25 mg, 0.36 mmol) was added and stirred at room temperature for 30 min. The solvent was removed under reduced pressure, and the residue was diluted with ethyl acetate. The organic layer was washed with saturated sodium bicarbonate solution and brine, then dried over $Na_2SO_4$. The solvent was removed under reduced pressure, and the residue was purified by column chromatography (hexane/ethyl acetate = 1/1 to 1/2) to afford compound 4 (50 mg, 0.11 mmol, 91%).

$^1H$ NMR (400 MHz, $CDCl_3$): δ 9.77 (s, 1H), 8.01 (s, 1H), 7.43 (t, *J* = 5.4 Hz, 1H), 6.54–6.47 (m, 1H), 6.20 (d, *J* = 15.8 Hz, 1H), 5.89 (d, *J* = 4.3 Hz, 1H), 5.27 (t, *J* = 5.2 Hz, 1H), 4.23 (d, *J* = 5.2 Hz, 1H), 4.18 (t, *J* = 4.7 Hz, 1H), 4.04–3.97 (m, 3H), 3.82 (dd, *J* = 5.4 Hz, 11.0 Hz, 1H), 3.49–3.44 (m, 4H), 2.16 (s, 3H).$^{13}C$ NMR (100 MHz, $CDCl_3$): δ 170.85, 162.58, 157.73, 157.36, 149.77, 138.83, 125.20, 124.63, 117.44, 114.58, 111.28, 89.00, 83.02, 81.79, 77.36, 70.23, 61.12, 58.99,

42.61, 20.89. HRMS (MALDI): calcd for $C_{17}H_{20}N_3O_8F_3Na$ $(M+Na)^+$ 474.1095, found 474.1094.

### Synthesis of 2′-*O*-methyl-5-aminoallyluridine-5′-triphospahte (5)

Compound 4 (193 mg, 0.43 mmol) and tributylammonium pyrophosphate (282 mg, 0.51 mmol) were dried under vacuum overnight. The compound 4 was dissolved in pyridine (2.0 mL). A solution of 2-chloro-4*H*-1,3,2-benzodioxaphosphorin-4-one (95 mg, 0.47 mmol) in 1,4-dioxane (2.0 mL) was added to the reaction mixture and stirred at room temperature for 30 min. Then, a solution of tributylamine (338 µL, 1.42 mmol) and tributylammonium pyrophosphate (282 mg, 0.51 mmol) in DMF (2.0 mL) was added, and the mixture was stirred for 1 h at room temperature. A 0.1 M solution of $I_2$ in pyridine/$H_2O$ (98:2, v/v) was added, and the reaction was stirred for 30 min at room temperature. After addition of 10% aqueous $Na_2S_2O_3$, the reaction was stirred for an additional hour. The mixture was diluted with aqueous NaCl and ethanol, and the product was precipitated by ethanol precipitation. The ethanol was removed, and the resulting precipitate was dried. The crude product was treated with 7% aqueous ammonia and shaken at room temperature for 2 h. Ammonia was removed under reduced pressure using a SpeedVac. The residue was purified by HPLC to yield compound 5 (0.15 mmol, 36%).

$^1H$ NMR (400 MHz, $D_2O$): δ 8.21 (s, 1H), 6.56 (s, 1H), 6.50–6.41 (m, 1H), 6.07 (d, *J* = 3.0 Hz, 1H), 4.56 (t, *J* = 5.7 Hz, 1H), 4.40–4.26 (m, 3H), 4.08–4.05 (m, 1H), 3.71 (d, *J* = 6.3 Hz, 2H), 3.54 (s, 3H). $^{31}P$ NMR (162 MHz, $D_2O$): δ −8.60 (d, *J* = 20.1 Hz), −12.97 (d, *J* = 19.8 Hz), −23.74 (t, *J* = 20.2 Hz). HRMS (MALDI): calcd for $C_{13}H_{21}N_3O_{15}P_3$ $(M-H)^-$ 552.0180, found 552.0161.

### Synthesis of 2′-*O*-methyl-5-(3-(3-(1*H*-indol-3-yl)propanamido)prop-1-en-1-yl)uridine-5′-triphospahte (6)

To a solution of compound 5 (21 mM, 200 µL, 4.2 µmol) in DMF, DIPEA (60 mM, 200 µL, 12 µmol in DMF) and 1-(3-(1*H*-indol-3-yl)propanoyl)pyrrolidine-2,5-dione (60 mM, 200 µL, 12 µmol in DMF) were added. The mixture was shaken at 40°C for 1.5 h. The solvent was partially removed under reduced pressure using a SpeedVac. The residue was purified by HPLC to afford compound 6 (2.9 µmol, 70%).

$^1H$ NMR (400 MHz, $D_2O$): δ 7.67 (s, 1H), 7.61 (d, *J* = 6.9 Hz, 1H), 7.34 (d, *J* = 7.4 Hz, 1H), 7.24 (s, 1H), 7.11–7.04 (m, 2H), 6.04 (d, *J* = 4.4 Hz, 1H), 5.96–5.88 (m, 1H), 5.76 (s, 1H), 4.57 (t, *J* = 5.3 Hz, 1H), 4.32–4.27 (m, 3H), 4.10 (t, *J* = 4.9 Hz, 1H), 3.71 (d, *J* = 5.9 Hz, 1H), 3.64 (d, *J* = 4.4 Hz, 1H), 3.54–3.51 (m, 3H), 3.12–3.08 (m, 2H), 2.65 (t, *J* = 6.8 Hz, 2H). $^{31}P$ NMR (162 MHz, $D_2O$): δ −9.00 (s), −13.81 (d, *J* = 19.6 Hz), −24.45 (t, *J* = 19.6 Hz). HRMS (MALDI): calcd for $C_{24}H_{30}N_4O_{16}P_3$ $(M-H)^-$ 723.0875, found 723.0859.

$^{1}H$, $^{13}C$ and $^{31}P$ NMR spectra were recorded on an AVHD 400 NB (Bruker, Billerica, MA, USA) using $CDCl_3$, DMSO-$d_6$, and $D_2O$ as the solvents. Mass spectra of all new compounds were measured on a JMS-700 instrument (JEOL, Tokyo, Japan) (for fast atom bombardment, FAB).

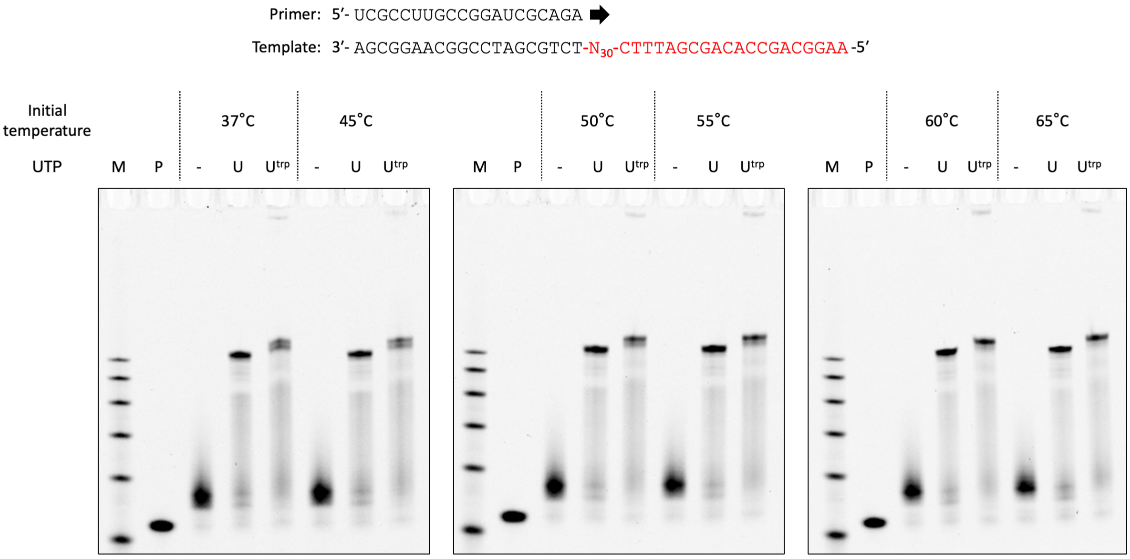


**Figure S2. Investigation of the optimal initial reaction temperature for the enzymatic synthesis of a dual-modified oligonucleotide library**

Gel images of primer extensions. "M" means 5′-FAM-labeled DNA 10 base ladder marker (20, 30, 40, 50, 60, 70 nt). "P" means 5′-FAM-labeled 2′-OMe modified primer. 0.4 µM 5′-FAM-labeled 2′-OMe forward primer, 0.5 µM 70 nt library template 2, 0.2 mM 2′-OMe-A, G, C, $U^{trp}$TP, 1.0 mM $MnSO_4$, and 300 ng/µL KOD DGLNK were used. The reaction temperature was initially set at each temperature for 5 min, and then increased to 74°C over 50 min and maintained at 74°C for an additional 5 min.

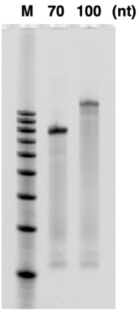


**Figure S3. Comparison of extension efficiency between both libraries with 30 or 60 nucleotides random region**

A gel image of primer extension. "M" means 5′-FAM-labeled DNA 10 base ladder marker (20, 30, 40, 50, 60, 70, 80, 90 and 100 nt). "70" means 70 nt dual-modified oligonucleotide library which contains 30 nt random region, and 70 nt library template 1 was used as DNA template. "100" means 100 nt dual-modified oligonucleotide library which contains 60 nt random region, and 100 nt library template was used as DNA template.

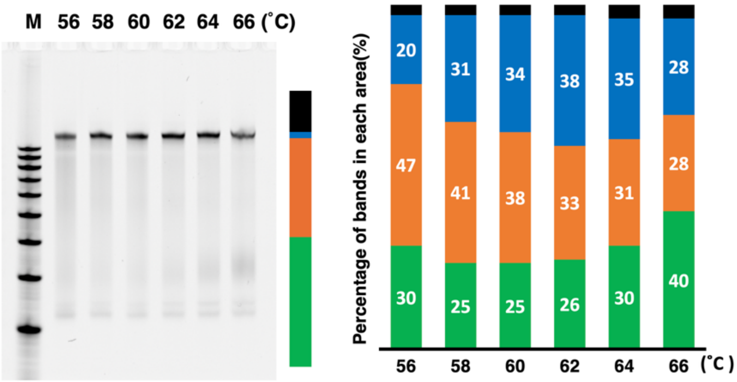


**Figure S4. Analysis of the effect of reaction temperature on the extension products**

The products of primer extension were classified into regions with shorter, incomplete, full, and excessive extensions. 0.4 µM 5′-FAM-labeled 2′-OMe forward primer, 0.5 µM 100 nt library template, 0.2 mM 2′-OMe-A, G, C, $U^{trp}$TP, 1.0 mM $MnSO_4$, and 600 ng/µL KOD DGLNK were used. The mixture was incubated at each temperature 4 h.

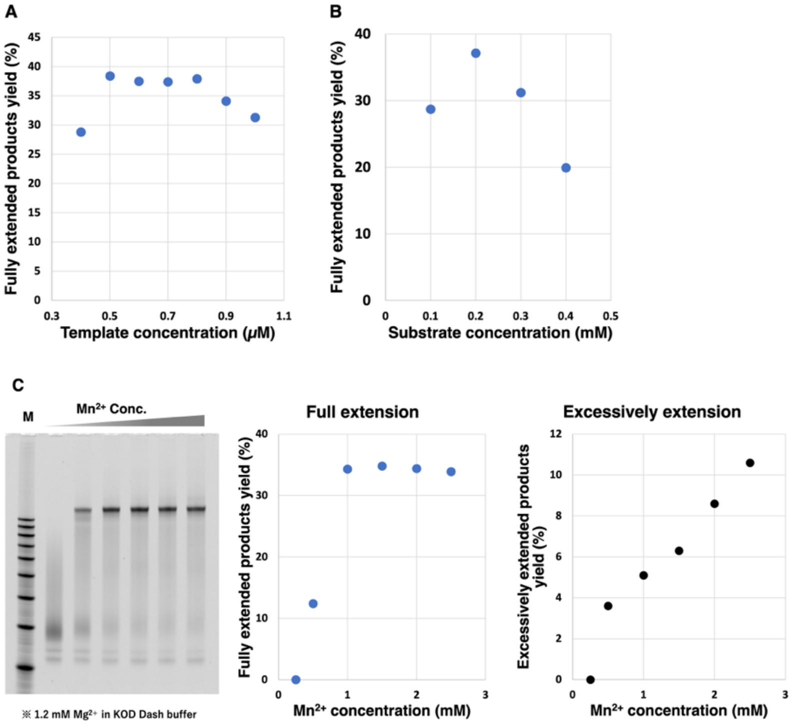


**Figure S5. Optimization of primer extension condition**

(A) Evaluation of the effect of template concentration on the fully extended products yield. (B) Evaluation of the effect of substrate concentration on the fully extended products yield. (C) Evaluation of the effect of $Mn^{2+}$ concentration on the fully extended products yield and excessively extended products yield.

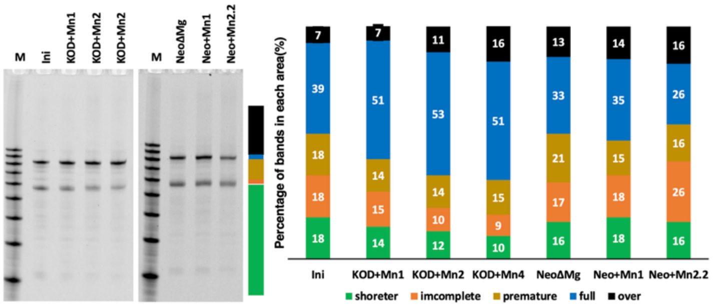



**Figure S6. Analysis of the effect of divalent metal ion on the extension products**

The products of primer extension were classified into regions with shorter, incomplete, premature, full, and excessive extensions. 0.4 µM 5′-FAM-labeled 2′-OMe forward primer, 0.5 µM 70 nt fidelity assay template, 0.2 mM 2′-OMe-A, G, C, $U^{trp}TP$, 1.0 mM $MnSO_4$, and 300 ng/µL KOD DGLNK were used. The mixture was incubated at each temperature 4 h. "Ini" designates the initial condition. Conditions using 1× KOD Dash® buffer (containing 1.2 mM $Mg^{2+}$) with the addition of 1.0, 2.0, and 4.0 mM $Mn^{2+}$ are labeled "KOD+Mn1," "KOD+Mn2," and "KOD+Mn4," respectively. Corresponding variants prepared with 1× PCR Buffer for KOD-Plus-Neo (containing no $Mg^{2+}$) are designated as follows: "Neo+Mn1" (1.2 mM $Mg^{2+}$, 1.0 mM $Mn^{2+}$), "NeoΔMg" (0 mM $Mg^{2+}$, 1.0 mM $Mn^{2+}$), and "Neo+Mn2.2" (0 mM $Mg^{2+}$, 2.2 mM $Mn^{2+}$).

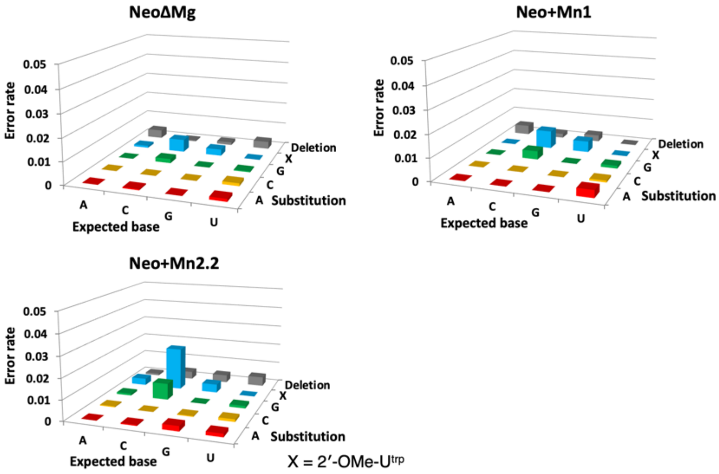


**Figure S7. The detail of mutations about each conditions**

Details of the mutations in each condition. Error rates were calculated from 9,000 bases for each condition.

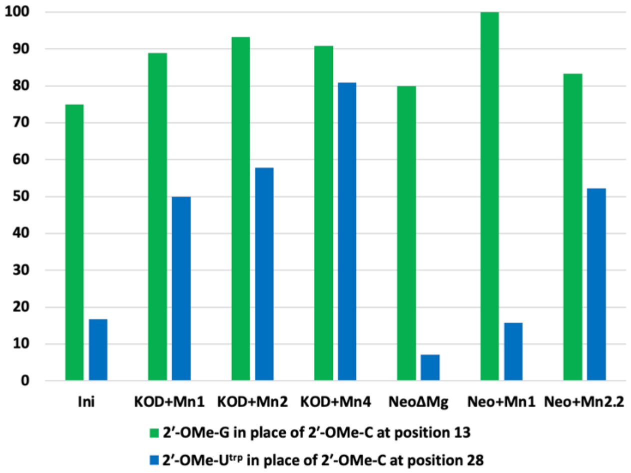


**Figure S8. Sequence selectivity of mutations**

The frequencies of 2′-OMe-G and 2′-OMe-$U^{trp}$ misincorporation in place of 2′-OMe-C at positions 13 and 28 was compared with those at other positions where 2′-OMe-C was expected to be incorporated.

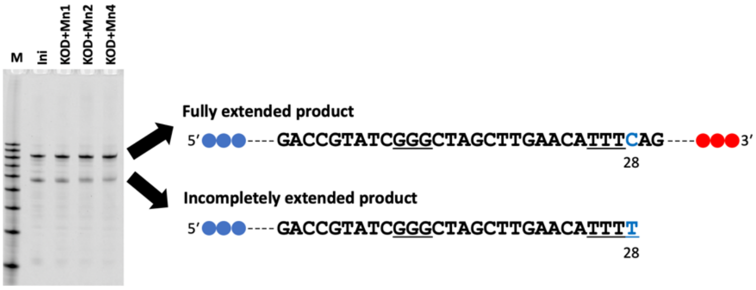


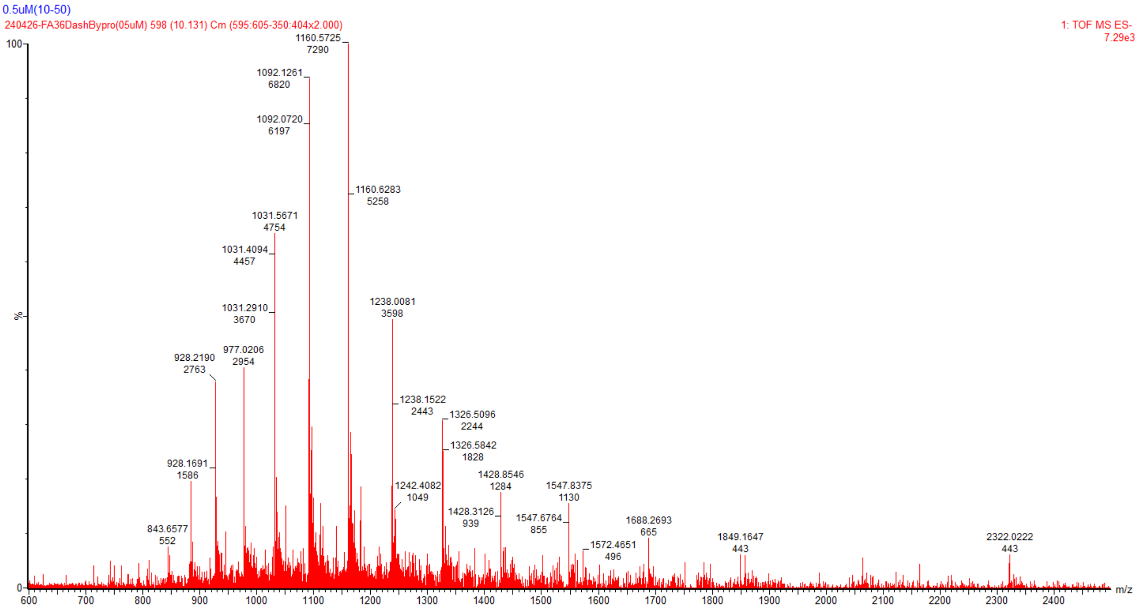


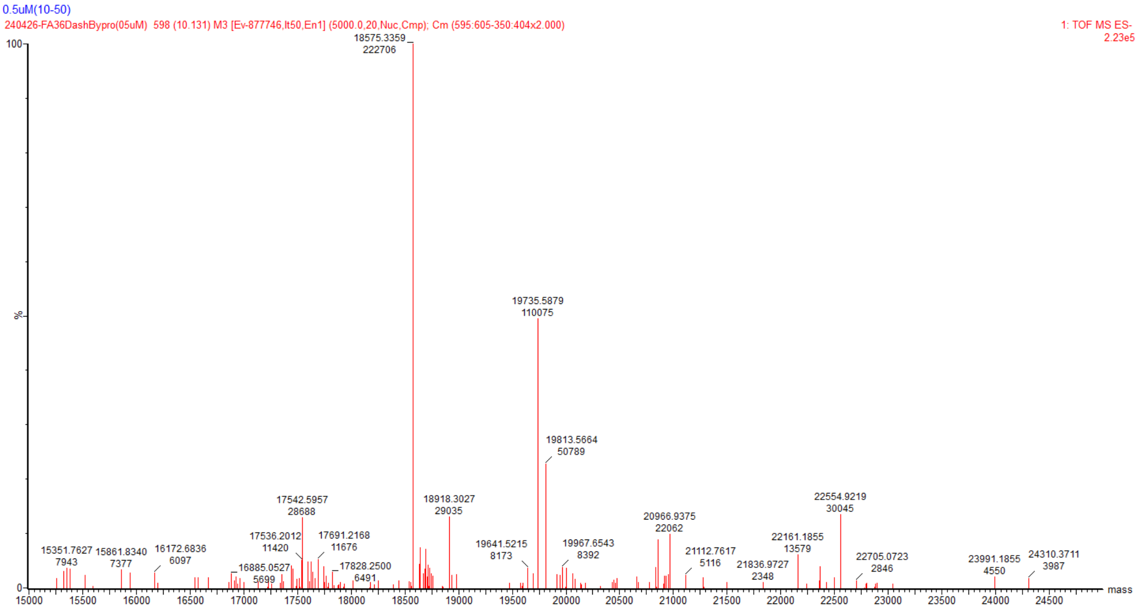


Calcd. $[M-H]^-$ = 18572.9, Found = 18575.3

**Figure S9. Identification of the incomplete extension bands observed during transcription**

The incomplete extension bands were cut and eluted from polyacrylamide gel. LC analysis was conducted using the ACQUITY UPLC H-Class system (Waters, Milford, MA, USA) with ACQUITY UPLC Oligonucleotide BEH C18 Column (1.7 μm, 2.1 mm × 100 mm, 50°C) determined by 260 nm absorbance. The sample was eluted (0.3 mL/min) with buffer A (15 mM triethylamine, 400 mM hexafluoro-2-propanol prepared in water) and buffer B (15 mM triethylamine, 400 mM hexafluoro-2-propanol prepared in methanol) with the following: 1 min 10% B, 15 min 50% B. MS analysis was performed using Xevo G2-S QTof (Waters) (negative mode). The MS results were deconvoluted using the MaxEnt3 program. The results obtained before deconvolution are shown above the results obtained after deconvolution.

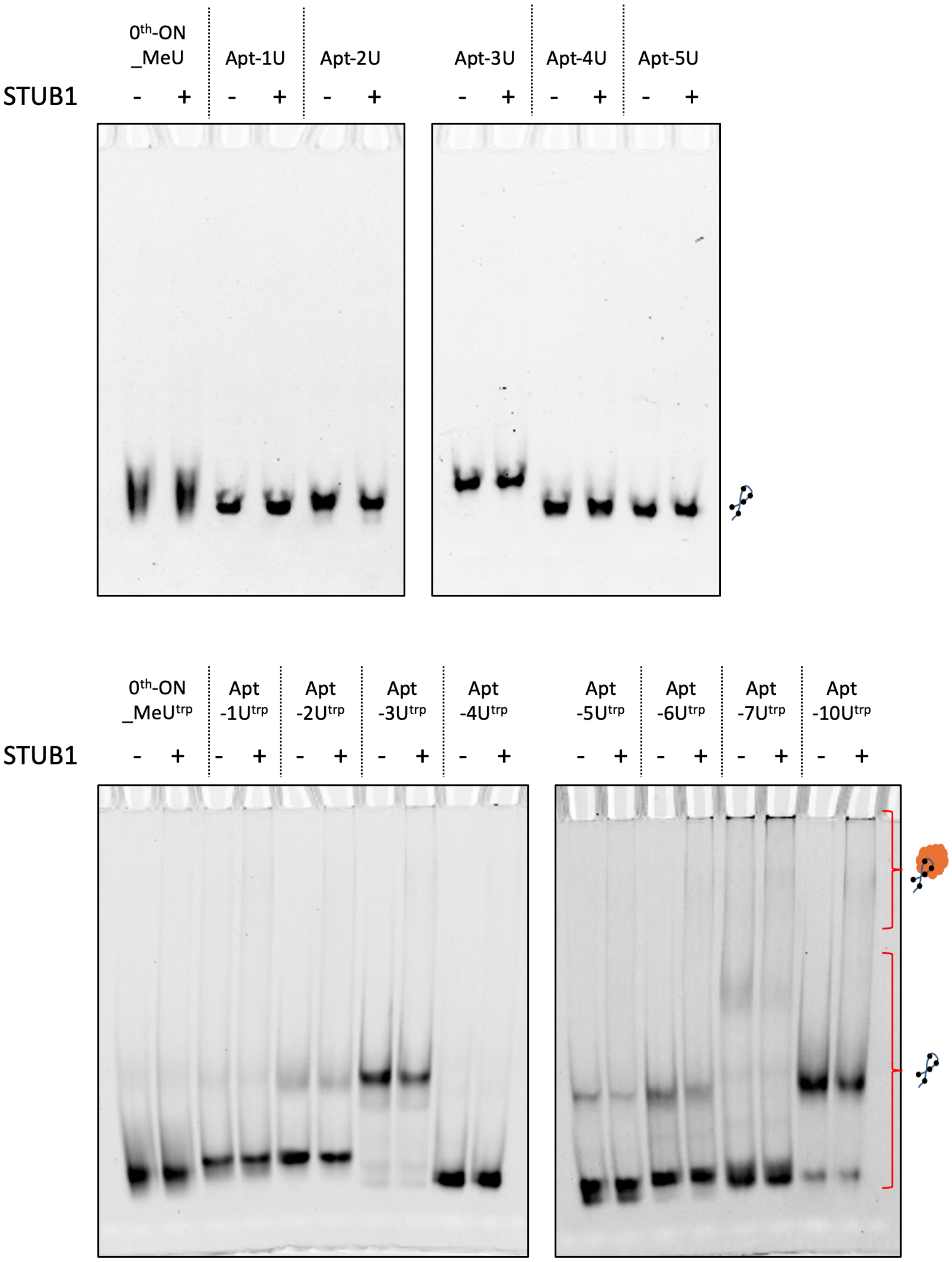



**Figure S10. Evaluation of Aptamer Binding Ability by EMSA**

Aptamer solution [aptamer (20 nM) in 1× PBS_AMT (8 mM $Na_2HPO_4$, 1.46 mM $KH_2PO_4$, 136 mM NaOAc, 2.68 mM KOAc, 0.5 mM $Mg(OAc)_2$, 0.05% Tween20)] was annealed by heating at 94°C for 1 min followed by gradual cooling to 25°C over 1 h. The annealed aptamer was then mixed with STUB1 solution [STUB1 (500 nM) in 1× PBS_AMT with salmon DNA (2 mg/mL)] and incubated at 37°C for 30 min. Subsequently, loading dye (0.01% bromophenol blue, 3.0% glycerol) was added, and the binding ability was assessed by native PAGE (5% acrylamide gel, room temperature, 200 V, 30 min).

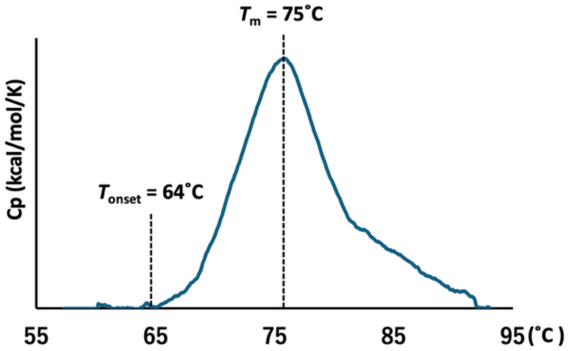


**Figure S11. Measurement of the heat change induced by primer-template dissociation using differential scanning calorimetry (DSC)**

5′-FAM-labeled 2′-OMe forward primer and forward primer_cDNA were prepared as final concentration of 0.5 μM in 1× KOD Dash® buffer, and 1.0 mM $MnSO_4$.

MicroCal PEAQ-DSC automated (Malvern Panalytical, Malvern, UK) was used to obtain the $T_{onset}$ values between 5′-FAM-labeled 2′-OMe forward primer and primer_cDNA. Thermal scans were conducted within the temperature range of 283–383 K at a 120 K/h scanning rate. Data was analyzed using the PEAQ-DSC Analysis software from Malvern Panalytical.

$^{1}H$ NMR, DMSO-$d_6$, 400 MHz

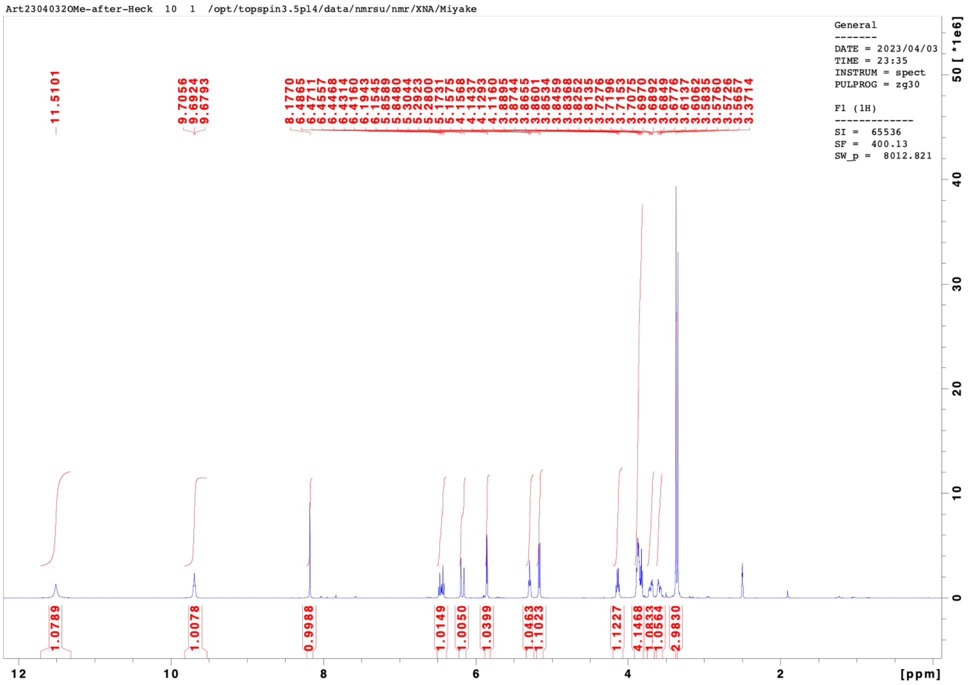



$^{13}C$ NMR, DMSO-$d_6$, 100 MHz

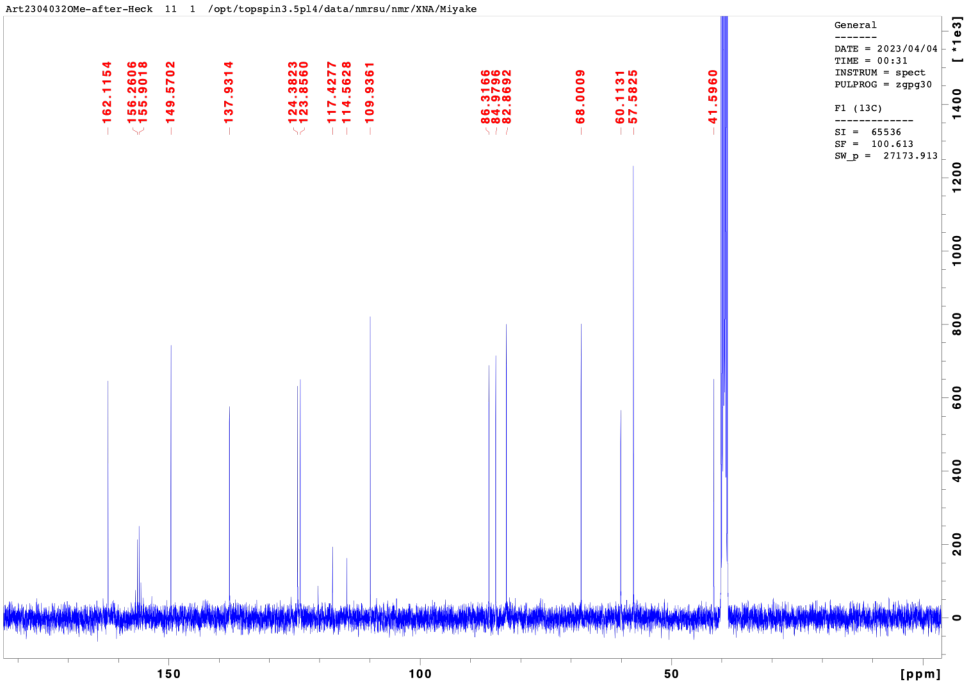



**Figure S12. $^{1}H$ and $^{13}C$ spectra of compound 2**

$^1H$ NMR, $CDCl_3$, 400 MHz

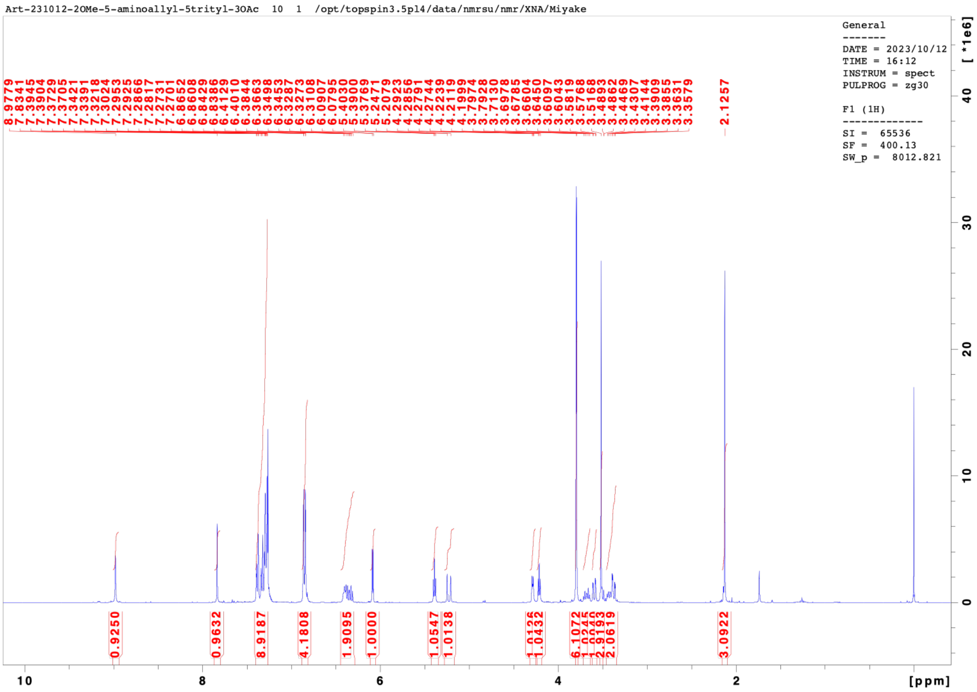


$^{13}C$ NMR, $CDCl_3$, 100 MHz

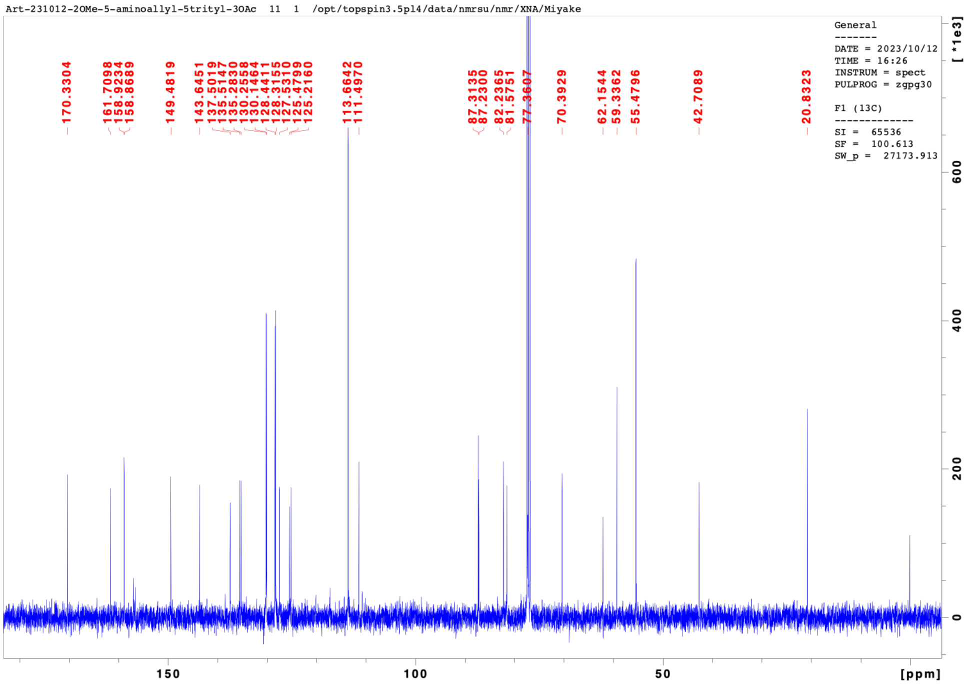


**Figure S13. $^1H$ and $^{13}C$ spectra of compound 3**

$^{1}H$ NMR, $CDCl_3$, 400 MHz

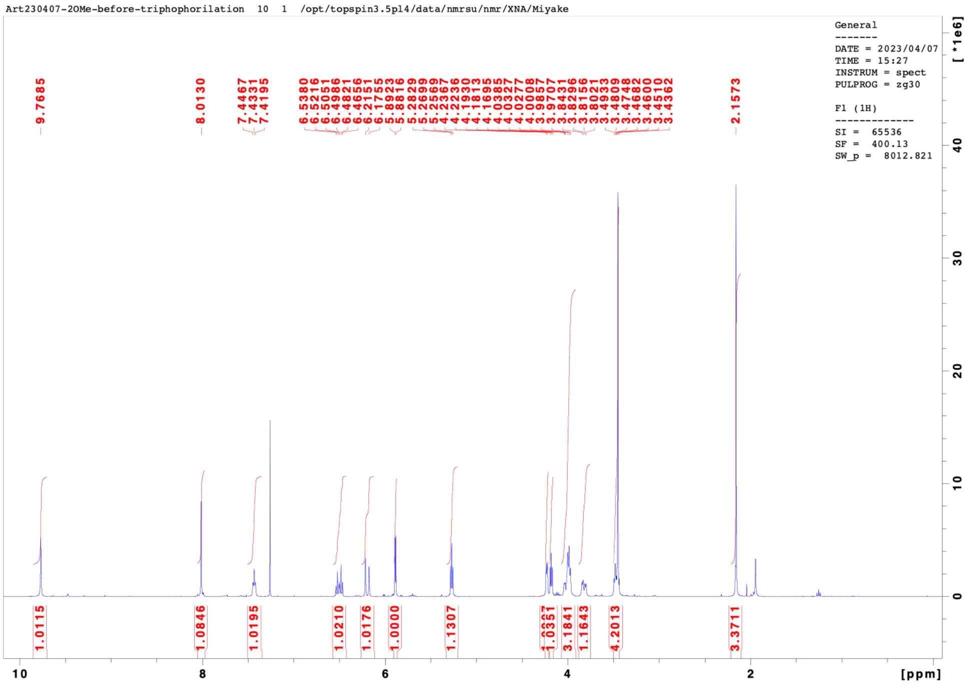


$^{13}C$ NMR, $CDCl_3$, 100 MHz

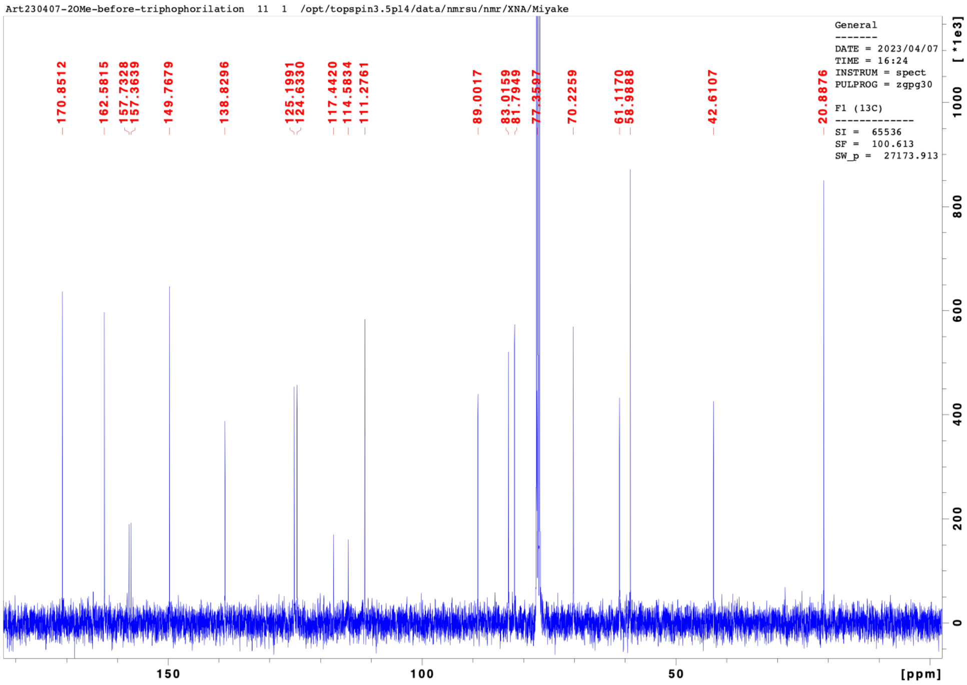


**Figure S14. $^{1}H$ and $^{13}C$ spectra of compound 4**

$^1H$ NMR, $D_2O$, 400 MHz

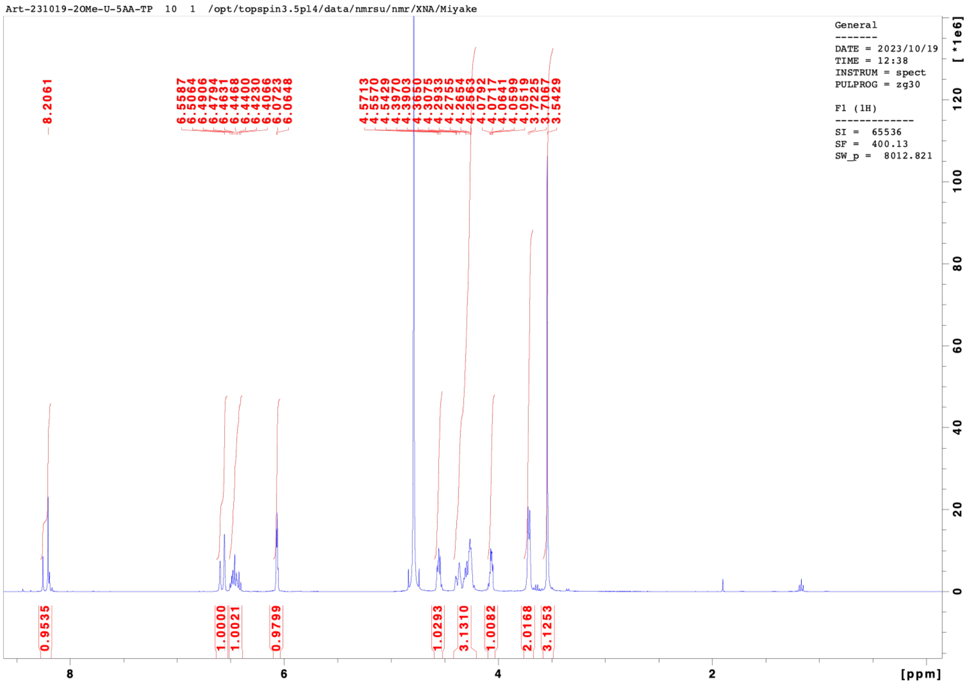


$^{31}P$ NMR, $D_2O$, 162 MHz

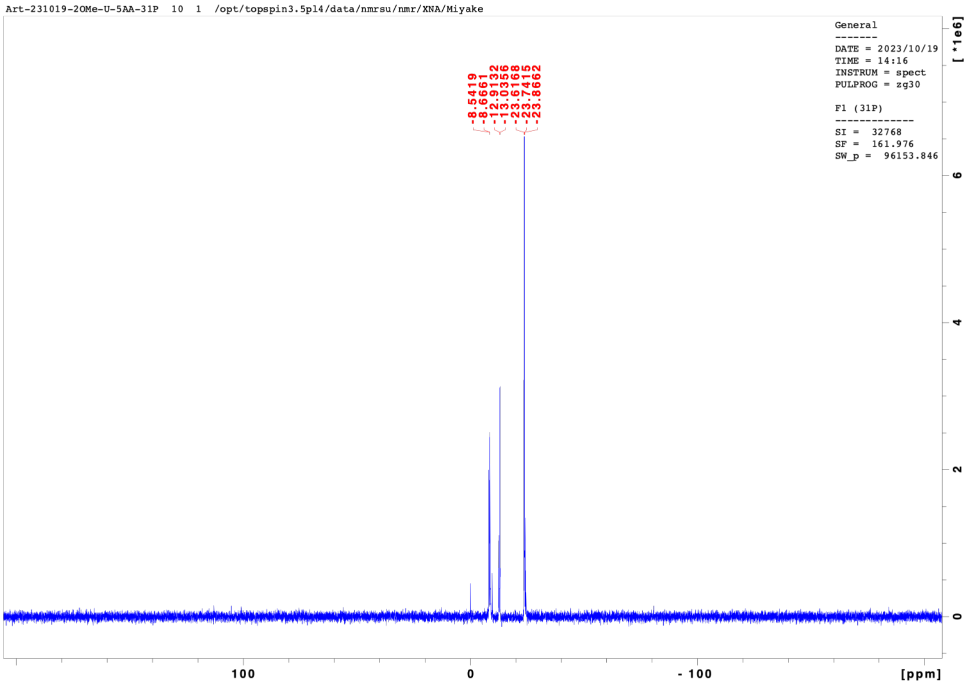


**Figure S15. $^1H$ and $^{13}C$ spectra of compound 5**

$^1H$ NMR, $D_2O$, 400 MHz

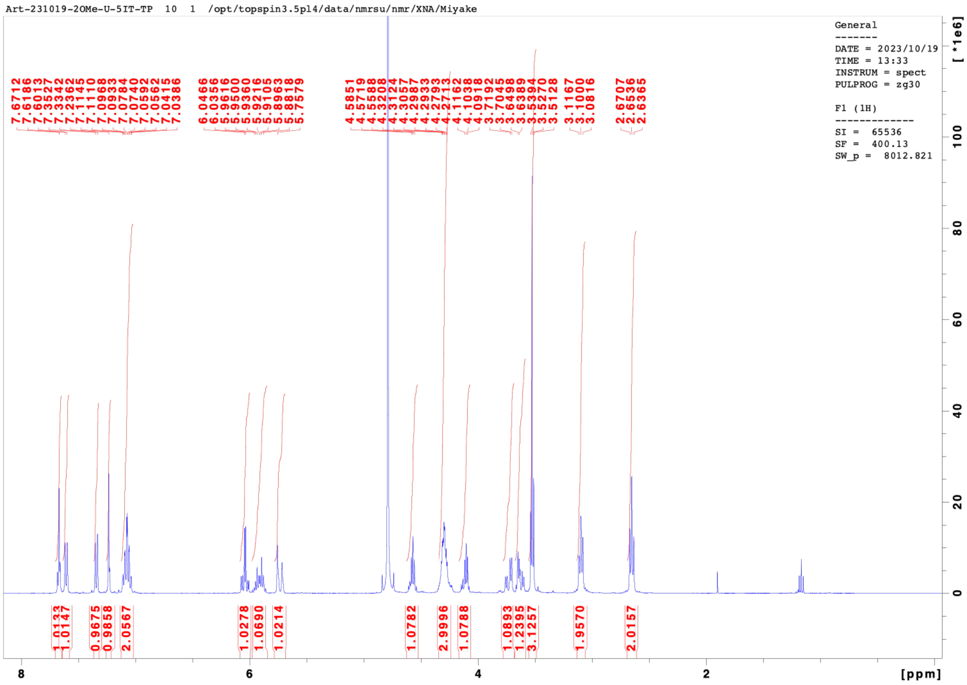


$^{31}P$ NMR, $D_2O$, 162 MHz

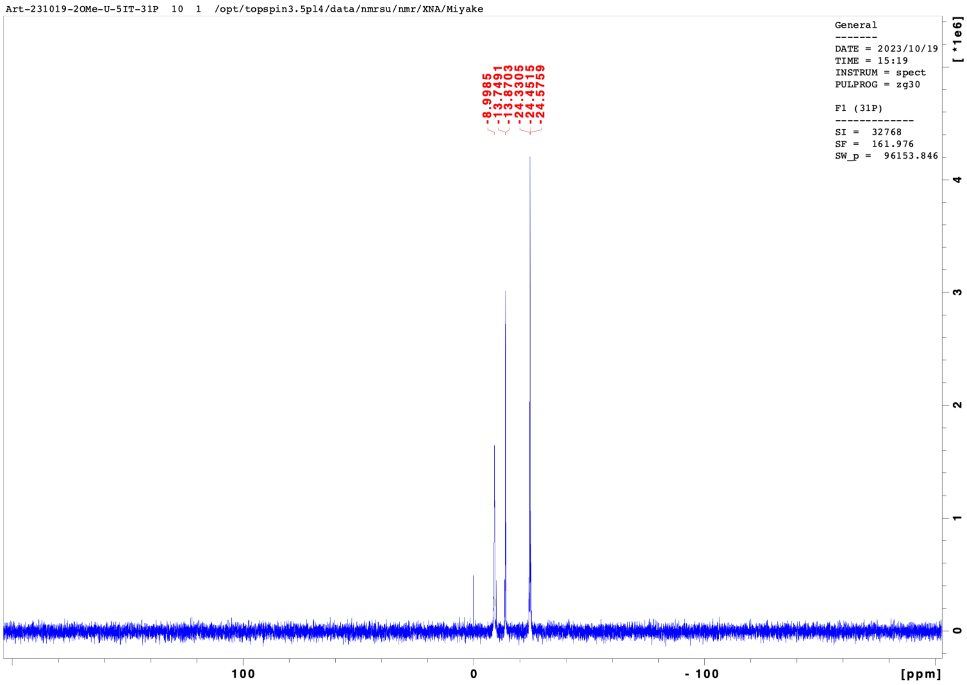


**Figure S16. $^1H$ and $^{13}C$ spectra of compound 6**

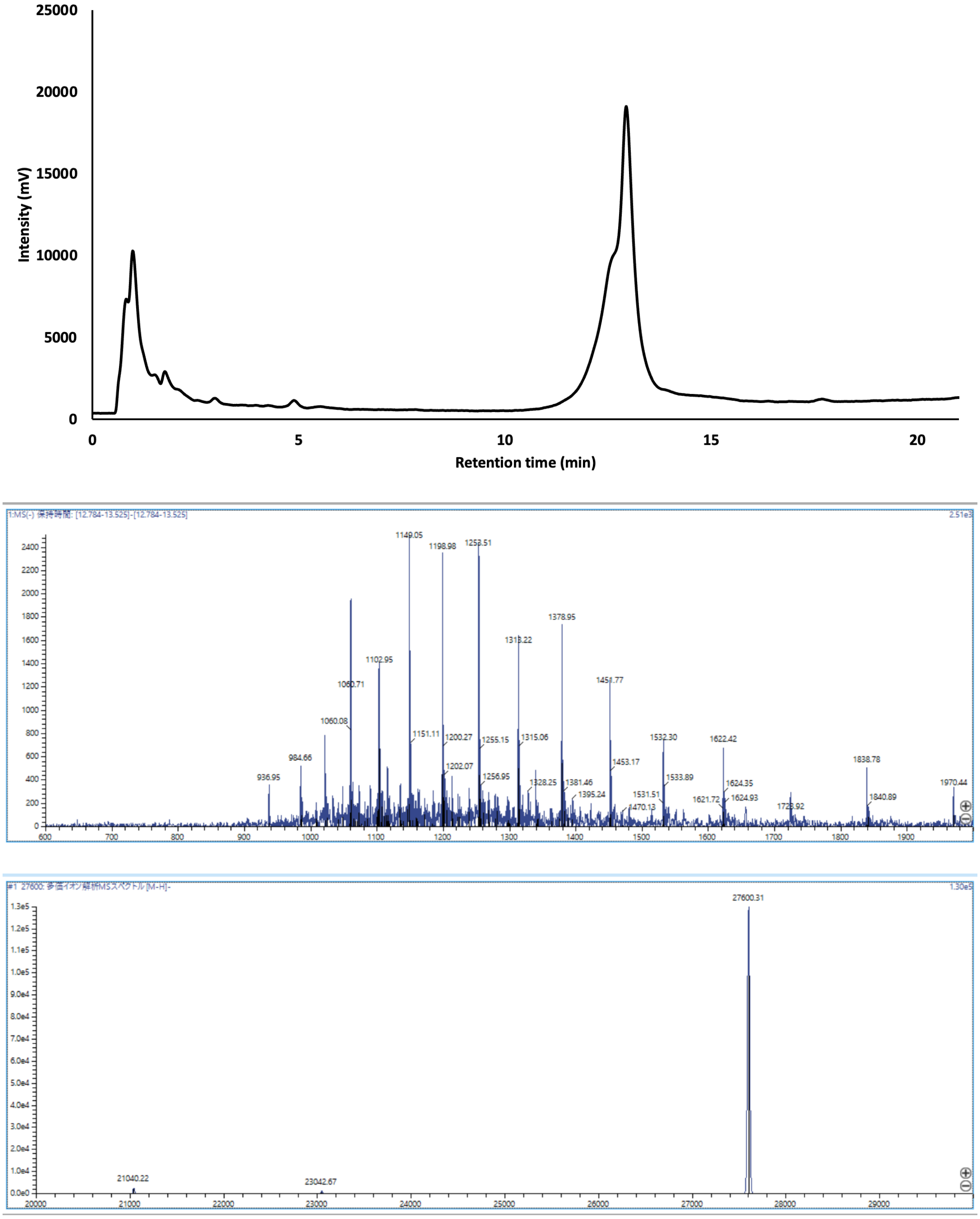


Calcd. $[M\text{-}H]^-$ = 27596.2, Found = 27600.3

**Figure S17. UV chromatogram and mass spectrometric data of 2′-OMe-$U^{trp}$ aptamer**

The incomplete extension bands were cut and eluted from polyacrylamide gel. LC analysis was conducted using the Prominence HPLC system (Shimadzu, Kyoto, Japan) with InertSustain C18 (HP 3 μm, 2.1 × 50 mm (GL Sciences, Tokyo, Japan)) determined by 260 nm absorbance. The column temperature was 60 °C. The sample was eluted (0.3 mL/min) with buffer A (7.2 mM triethylamine, 95 mM hexafluoro-2-propanol prepared in water) and buffer B (methanol) with the following: 1 min 25% B, 21 min 55% B. MS analysis was performed using LCMS-2050 (Shimadzu) (ESI negative mode). The MS results were deconvoluted using the LabSolutions Insigh Biologics (Shimadzu). The results obtained before deconvolution are shown above the results obtained after deconvolution.

**Table S1. Sequences of DNA libraries, primers, and templates that were used in this study**

PHO, and Cy5 indicate phosphate, and Cyanine5. N indicates mix of A, G, C, and T.

| Name | Sequence |
| --- | --- |
| Forward primer_PHO | PHO-TCGCCTTGCCGGATCGCAGA |
| Forward primer_cDNA | TCTGCGATCCGGCAAGGCGA |
| 70 nt library template 1 | GGTGTCAGGCTCACGGACCANNNNNNNNNNNNNNNNNNNNNNNNNNNNNNTCTGCGATCCGGCAAGGCGA |
| 100 nt library template | GGTGTCAGGCTCACGGACCANNNNNNNNNNNNNNNNNNNNNNNNNNNNNNNNNNNNNNNNNNNNNNNNNNNNNNNNNNNNTCTGCGATCCGGCAAGGCGA |
| 70 nt library template 2 | AAGGCAGCCACAGCGATTTCNNNNNNNNNNNNNNNNNNNNNNNNNNNNNNTCTGCGATCCGGCAAGGCGA |
| 70 nt fidelity assay template | ACTCGCTCGGCCATGTAATCCTGAAATGTTCAAGCTAGCCCGATACGGTCTCTGCGATCCGGCAAGGCGA |
| Reverse primer 1 | Cy5-GGTGTCAGGCTCACGGACCA |
| Reverse primer 2 | AAGGCAGCCACAGCGATTTC |
| 5′-Cy5-labeled reverse primer 2 | Cy5-AAGGCAGCCACAGCGATTTC |
| Apt-1U template | AAGGCAGCCACAGCGATTTCCACGTATGTGTCGGCACCCTAAATCACCGTTCTGCGATCCGGCAAGGCGA |
| Apt-2U template | AAGGCAGCCACAGCGATTTCGCTCTCGTACAATGCTCGGGTCACTGTCGGTCTGCGATCCGGCAAGGCGA |
| Apt-3U template | AAGGCAGCCACAGCGATTTCATTACAATACAATTTTCCCCGGCAATTGGGTCTGCGATCCGGCAAGGCGA |
| Apt-4U template | AAGGCAGCCACAGCGATTTCAATCCACTCGATCAATGCATGATCCGCATCTCTGCGATCCGGCAAGGCGA |
| Apt-5U template | AAGGCAGCCACAGCGATTTCGGCACCCAGTTTGCTAAGCTGCCGCACGACTCTGCGATCCGGCAAGGCGA |
| Apt-1$U^{trp}$ template | AAGGCAGCCACAGCGATTTCCCACCCAACCCATCCACAACGCTAGGGCAGTCTGCGATCCGGCAAGGCGA |
| Apt-2$U^{trp}$ template | AAGGCAGCCACAGCGATTTCCGACCACCAAACGGAGGCACGATCAACACCTCTGCGATCCGGCAAGGCGA |
| Apt-3$U^{trp}$ template | AAGGCAGCCACAGCGATTTCGTTCCCCCGGGTTAATACGACACCAAGCCATCTGCGATCCGGCAAGGCGA |

| | |
|---|---|
| Apt-4$U^{trp}$ template | AAGGCAGCCACAGCGATTTCGTCCACCGAACGCACAGCACA<br>AGCACGGATTCTGCGATCCGGCAAGGCGA |
| Apt-5$U^{trp}$ template | AAGGCAGCCACAGCGATTTCCCAACCCCCGAGGTGAACAGC<br>ACCACCTTGTCTGCGATCCGGCAAGGCGA |
| Apt-6$U^{trp}$ template | AAGGCAGCCACAGCGATTTCGGGGTCCGGGACAACAGCATG<br>GACAAAGCCTCTGCGATCCGGCAAGGCGA |
| Apt-7$U^{trp}$ template | AAGGCAGCCACAGCGATTTCGGTCCCCCACACATCAACATA<br>GCGCAATGCTCTGCGATCCGGCAAGGCGA |
| Apt-10$U^{trp}$ template | AAGGCAGCCACAGCGATTTCTCCCCGGGGAGGACCATACCA<br>TCAAAACACTCTGCGATCCGGCAAGGCGA |

**Table S2. Sequences of 2′-OMe primer and aptamers**

The positions of 2′-OMe-$U^{trp}$ are shown as X. FAM indicates 6-carboxyfluorescein.

| New name | Sequence |
|---|---|
| 5′-FAM-labeled 2′-OMe forward primer | FAM-UCGCCUUGCCGGAUCGCAGA |
| Apt-1U | FAM-UCGCCUUGCCGGAUCGCAGAACGGUGAUUUAGGGUG<br>CCGACACAUACGUGGAAAUCGCUGUGGCUGCCUU |
| Apt-2U | FAM-UCGCCUUGCCGGAUCGCAGACCGACAGUGACCCGAG<br>CAUUGUACGAGAGCGAAAUCGCUGUGGCUGCCUU |
| Apt-3U | FAM-UCGCCUUGCCGGAUCGCAGACCCAAUUGCCGGGGAA<br>AAUUGUAUUGUAAUGAAAUCGCUGUGGCUGCCUU |
| Apt-4U | FAM-UCGCCUUGCCGGAUCGCAGAGAUGCGGAUCAUGCAU<br>UGAUCGAGUGGAUUGAAAUCGCUGUGGCUGCCUU |
| Apt-5U | FAM-UCGCCUUGCCGGAUCGCAGAGUCGUGCGGCAGCUUA<br>GCAAACUGGGUGCCGAAAUCGCUGUGGCUGCCUU |
| Apt-1$U^{trp}$ | FAM-UCGCCUUGCCGGAUCGCAGACXGCCCXAGCGXXGXG<br>GAXGGGXXGGGXGGGAAAXCGCXGXGGCXGCCXX |
| Apt-2$U^{trp}$ | FAM-UCGCCUUGCCGGAUCGCAGAGGXGXXGAXCGXGCCX<br>CCGXXXGGXGGXCGGAAAXCGCXGXGGCXGCCXX |
| Apt-3$U^{trp}$ | FAM-UCGCCUUGCCGGAUCGCAGAXGGCXXGGXGXCGXAX<br>XAACCCGGGGGAACGAAAXCGCXGXGGCXGCCXX |
| Apt-4$U^{trp}$ | FAM-UCGCCUUGCCGGAUCGCAGAAXCCGXGCXXGXGCXG<br>XGCGXXCGGXGGACGAAAXCGCXGXGGCXGCCXX |
| Apt-5$U^{trp}$ | FAM-UCGCCUUGCCGGAUCGCAGACAAGGXGGXGCXGXXC<br>ACCXCGGGGGXXGGGAAAXCGCXGXGGCXGCCXX |

| | |
| --- | --- |
| Apt-6$U^{trp}$ | FAM-UCGCCUUGCCGGAUCGCAGAGGCXXXGXCCAXGCXGXXGXCCCGGACCCCGAAAXCGCXGXGGCXGCCXX |
| Apt-7$U^{trp}$ | FAM-UCGCCUUGCCGGAUCGCAGAGCAXXGCGCXAXGXXGAXGXGXGGGGGACCGAAAXCGCXGXGGCXGCCXX |
| Apt-10$U^{trp}$ | FAM-UCGCCUUGCCGGAUCGCAGAGXGXXXXGAXGGXAXGGXCCXCCCCGGGGAGAAAXCGCXGXGGCXGCCXX |
